# The operation of the *Drosophila* central complex during inverted locomotion

**DOI:** 10.64898/2026.12.20.775616

**Authors:** Peter Mussells Pires, Stephen C. Thornquist, Jazz L. Weisman, L. F. Abbott, Gaby Maimon

**Affiliations:** Laboratory of Integrative Brain Function and Howard Hughes Medical Institute, The Rockefeller University, New York, NY, USA; Present address: Department of Brain and Cognitive Sciences, MIT, Cambridge, MA, USA; Mortimer B. Zuckerman Mind Brain Behavior Institute, Department of Neuroscience, Columbia University, New York, NY, USA; Kavli Institute for Brain Science, Columbia University, New York, NY, USA

## Abstract

We studied two cell populations in the *Drosophila* central complex as flies walked upside down and right-side up. We found that the angular variable signaled by EPG neurons rotates in the same direction in the brain when *Drosophila* turn in a given egocentric direction (i.e., to their left or right), whether flies are or are not inverted. Similarly, asymmetrically stimulating PFL3 neurons, which convert the EPG signal into a steering command in left/right premotor centers, caused flies to turn in a fixed egocentric direction independently of their orientation to gravity. These results speak against EPG neurons signalling the heading of the fly in a classical allocentric coordinate system referenced to fixed directions in the world such as north. Three viable alternatives––including the idea that the position of the EPG bump signals the angle toward a fixed world landmark, reported in the egocentric coordinates of the fly––are discussed.

## Introduction

Head-direction cells fire preferentially when an animal is facing a specific direction in the world^1–4^, providing a key angular signal for guiding navigation and building spatial memories. The experiments that first identified head-direction cells in rats^1^, as well as many of the subsequent studies on the neural correlates of animals’ sense of space^5^, focused on navigation within the horizontal plane. Most animals, however, are not restricted to navigating in two dimensions (2D). Swimming and flying animals can move freely in all three dimensions (3D), and arboreal mammals, as well as many arthropods, often locomote on complex three-dimensional surfaces such as the branches of a tree. Keeping track of one’s orientation in 3D would seem useful during such behaviors.

Computing orientation in 3D is significantly more complex than doing so in 2D^6^. An animal’s 3D orientation is determined by rotations around three body axes—yaw, pitch and roll (Figure 1A). Importantly, the same set of rotations applied in a different order can result in a different final orientation of the animal (rotations do not commute). Non-commutativity implies that the brain cannot track an animal’s 3D orientation by integrating yaw, pitch and roll rotations separately. Studies in mammals have begun to shed light on how brains deal with three spatial dimensions, suggesting species-specific solutions shaped by ethological needs^2,7–11^. A comprehensive picture of how an animal’s navigation system functions in 3D—for example, how estimates of current orientation interact with a goal direction and the motor system to instruct reorientations through 3D rotations—is lacking. The *Drosophila* system is well poised to address this deficiency, given the experimental tractability of the central complex: a set of interconnected structures located in the middle of the brain, which are involved in navigational calculations^12–14^ (Figure 1B).

**Figure 1.**
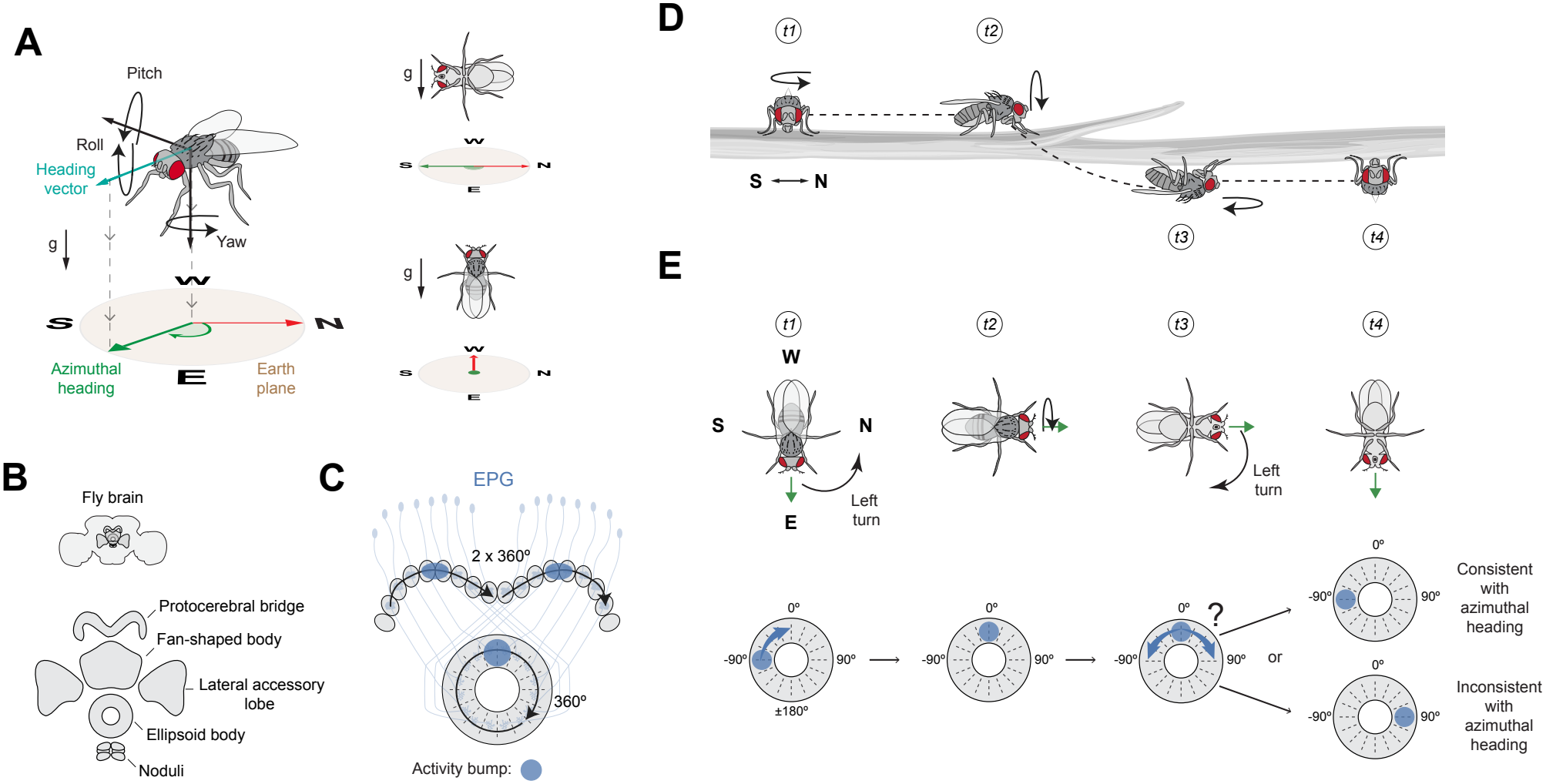
An experimental prediction for the EPG bump of the *Drosophila* central complex if it were to signal azimuthal-heading in 3D. **(A)** Left: The fly’s body axes define three egocentric rotations (yaw, pitch and roll). The horizontal plane defined by the gravity vector (g) forms an allocentric reference frame with the cardinal directions (N, E, S, W). The azimuthal heading is obtained by projecting the fly’s heading vector (teal arrow pointing out of the fly’s head) into the horizontal plane, and taking the angle relative to a reference direction, in this case north (red arrow). Right: The fly’s azimuthal-heading direction is shown for two additional orientations. Note that when the fly is walking up a vertical surface (bottom right example), the azimuth of the fly’s heading is not defined. A second singularity exists for the downward orientation (not shown). **(B)** Fly brain (top) and exploded view of the central complex and the lateral accessory lobes (bottom). Throughout this paper, brain structures are viewed from the posterior side such that the left side of the brain corresponds to the left side of the page. **(C)** Schematic of EPG neurons (light blue). These cells express a bump of activity in the ellipsoid body and copies of the signal in the left and right bridge (blue ovals). By convention, we measure the angle of the EPG bump of activity in the ellipsoid body (i.e., its phase) as positive in the clockwise direction. **(D)** A fly walking on a tree branch performs a series of rotations. **(E)** The fly shown in panel D, viewed from above, alongside the predicted movement of the EPG bump in the ellipsoid body at each timepoint. (See text for details.)

A population of head-direction cells, called EPG neurons, are found in the central complex. EPG neurons express a localized calcium elevation, termed a "bump", within the circular *ellipsoid body*^3^ (Figure 1C). The position of this bump around the circle, i.e., its *phase*, tracks the orientation of a fly relative to a distant landmark^3,15^. The EPG phase has therefore been interpreted as reporting the fly’s heading angle in a world-referenced or allocentric coordinate system^16,17^. Previous studies have revealed how the EPG phase is updated via external-sensory^18–21^ and self-generated inputs^22,23^, and how it is used to guide steering^15,24,25^. Studies have also shown how downstream neurons compute spatial variables (for example, the direction of travel or wind) that are referenced to the EPG phase^16,17,26,27^, suggesting that the central complex uses at least one common coordinate system for navigation-related calculations. All these studies focused on upright flies navigating within a virtual horizontal plane. Here we extend this work to include different 3D orientations of the fly.

Specifically, we test the hypothesis that the EPG phase tracks the azimuthal angle of the fly’s heading in an allocentric reference frame defined by gravity (Figure 1A). To perform this test, we measured, in flies walking right-side up and upside down, the direction in which the EPG phase rotates when flies perform locomotor turns in darkness. We further constrained how the central complex functions in 3D by assessing the relationship between the activation of PFL3 neurons––which use the EPG phase to generate a steering signal––and the turns that they induce in flies oriented variably to gravity. We discovered that both the EPG signal and the steering signal maintain the same relationship between their activity and the fly’s egocentric yaw rotations independently of the fly’s orientation to gravity. These results are at odds with a model in which the EPG phase signals the heading of the fly in a globally consistent, allocentric, reference frame. The data are instead consistent with the EPG phase indicating either: 1) a world-referenced compass direction in the egocentric coordinate system of the fly (e.g., “north is 90° to my left” rather than “I am facing east”); 2) a modified azimuthal angle, called the *tilted azimuth*, which has been proposed for rodent head-direction systems^8,9,28^; or 3) the heading angle in the local plane, with no adjustments made when the fly reorients itself with respect to gravity. We end the paper by relating our results to studies in mammals^2,8,9,29^ and addressing their implications for 3D navigation more broadly.

## Results

### Azimuthal heading in 3D

Flies can land upside down and walk on ceilings with ease^30^. Which angular variable does the EPG phase track in the context of such behaviors? A natural hypothesis is that the EPG phase signals the heading angle of the fly in a reference frame defined by the surface of the earth. This angle, which we call the *azimuthal heading*, is computed by projecting a vector pointing out between the fly’s eyes, along its head direction (labeled as the "heading vector" in Fig. 1A), onto the horizontal plane defined by gravity and determining the angle between this projection and a reference direction such as north (Figure 1A). The azimuthal-heading hypothesis is attractive because, if it were true, the EPG phase would provide a world-centered reference frame across all 3D poses of the fly. Because the EPG phase anchors many other central-complex signals, this encoding scheme could simplify the ability of the central complex to guide 3D navigational tasks.

The EPG system uses external cues to track heading^3,18,19,21^, but it can also operate in the absence of such cues by integrating the rotations of the fly’s body^22,23^, which is the signaling mode we focus on here. When a fly walks on a 2D horizontal plane, only rotations about the yaw axis need to be integrated to update the heading estimate. In 3D, the situation is more complex. Suppose a fly is walking along a tree branch and makes the following maneuvers (Figure 1D). Initially facing east, the fly turns left by 90° (*t1*), then rolls 180° to the underside of the branch (*t2*) and finally turns left again by 90° (*t3*), ending up facing east again (*t4*). Imaging experiments on head-fixed flies have revealed that when a fly makes a 90° left turn while right-side up, the EPG bump rotates 90° clockwise in the ellipsoid body^3,22,23^ (Figure 1E, *t1*). After a 180° roll around the branch, yielding an upside-down posture, the fly’s azimuthal heading remains unchanged (i.e., she still points north); if the EPG phase tracked this angle, it should remain unchanged as well (Figure 1E, *t2*). Once the fly is upside down, she performs a second left turn (Figure 1E, *t3*) and if the EPG phase were to continue reporting the azimuthal-heading angle, it would need to rotate 90° counter-clockwise with this turn to bring the EPG phase back to its original position in the ellipsoid body, achieving a net

zero phase shift (90° - 90° = 0°) (Figure 1E, *t4* top). Alternatively, it is conceivable that the EPG phase could rotate in the same clockwise direction for both left turns, consistently tracking the flies’ egocentric rotations. In this case the EPG phase would end up shifted by 90° + 90° = 180° relative to its initial position at the end of all the maneuvers (Figure 1E, *t4* bottom) despite the fact that the fly is facing east both at the start and at the end, meaning that the EPG phase would not faithfully track azimuthal heading. This thought experiment illustrates a clear prediction of the azimuthal-heading hypothesis: the relationship between the fly’s yaw rotations and the EPG phase should flip when a fly is inverted.

### EPG phase rotations in inverted flies

We developed an experimental setup that allowed us to record the calcium activity of EPG neurons from tethered flies walking either right-side up or upside down. The system consisted of an air-cushioned ball linked to a second ball beneath it by a vertical pin, such that both balls’ rotations were yoked and restricted to the yaw axis (Figure 2A, left). As a result, a fly positioned on either ball could only turn in place; it could not walk forward or sideways. In the right-side up configuration, flies were placed on the top ball. In the upside-down configuration, flies were inverted and placed abutting the bottom surface of the lower ball (Figure 2A, right). Both when the fly was right-side-up and when it was upside-down, we tracked the rotations of the top ball (using a camera) to assess the fly’s turns. Note that when a fly makes a left turn while upside down, from the camera’s perspective, the top ball rotates in the opposite direction than when the fly makes a left turn while right-side up (Figure 2A, black arrows).

**Figure 2.**
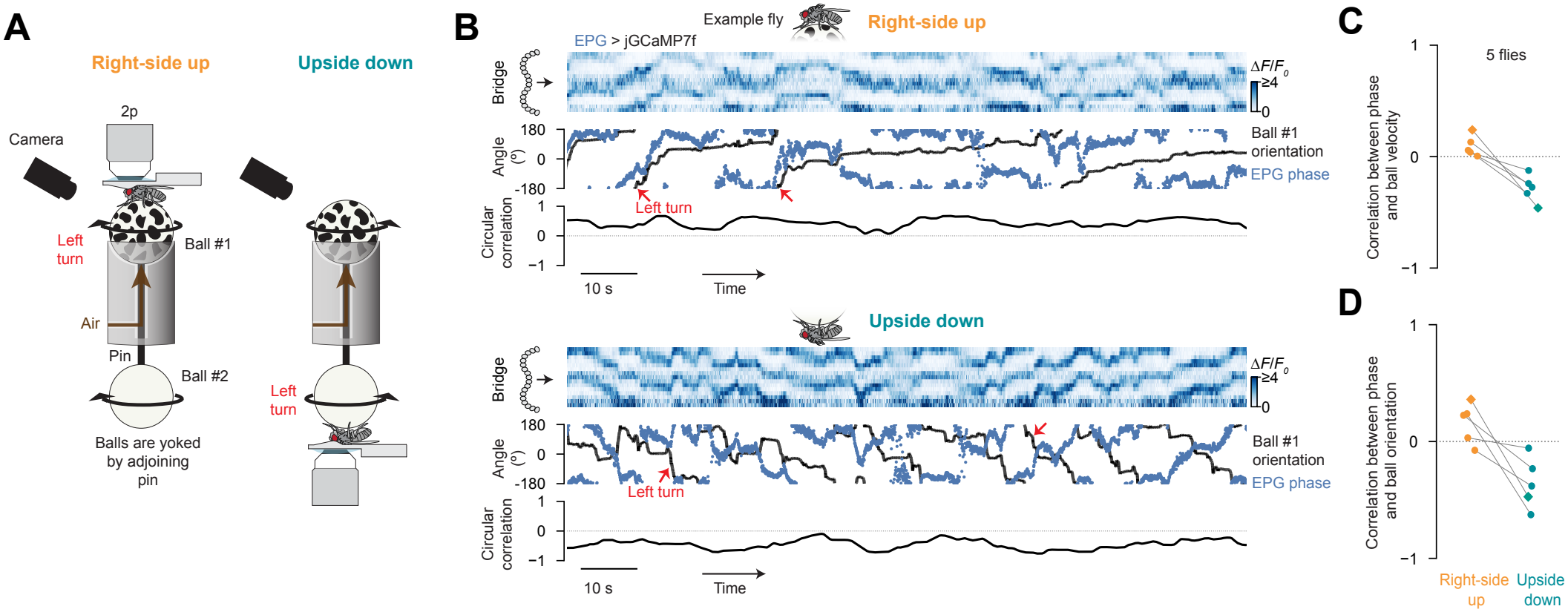
The EPG bump rotates in the same direction in the brain for a given yaw rotation of the fly, independently of whether the fly is right-side up or upside down. (A) Schematic of the experimental setup for recording EPG activity in right-side up and upside-down flies. In both configurations, the fly is depicted as making a left turn. The apparatus consists of two ∼6 mm balls connected with a pin. The flies cannot walk forward or sideways when placed abutting either ball, but they are free to rotate in place. We always track the rotations of the top ball with a camera; note that the top ball, from the perspective of the camera, rotates in opposite directions for the identical turn of the fly when she is right-side up vs. upside-down. (B) Top: example recording from a fly in the right-side up configuration showing jGCaMP7f activity from EPG neurons in the protocerebral bridge (top row), the orientation of the top ball overlayed with the EPG phase (middle row) and the circular correlation between the ball angle and the EPG phase over a 2 s sliding window. Red arrows highlight some left turns. Bottom: a recording from the same fly during the upside-down configuration. **(C)** Mean correlation between the EPG phase velocity and the ball velocity for individual flies in both orientations. The data represented by the diamonds and for the example fly shown in B. **(D)** Same as in panel C, but for the circular correlation between the EPG phase and the orientation of the top ball, computed over a 2 s sliding window.

We expressed the fluorescent calcium sensor jGCaMP7f^31^ in EPG neurons and imaged their axonal outputs in the protocerebral bridge using two-photon microscopy. Due to the anatomical projection pattern of EPG neurons from the ellipsoid body to the bridge^32^, each side of the bridge expresses a copy of the EPG bump^22,23^ (Figure 1C). To visualize the relationship between EPG activity and flies’ turning behavior, we plotted the EPG bridge activity over time alongside the orientation of the top ball, the movements of which correspond to the same changes in azimuthal heading in both imaging configurations (Figure 2B).

In the right-side up configuration, we observed that when a fly turned to its left, the bumps of activity in the bridge tended to move from left to right (Figure 2B, top, red arrows), as expected^22,23^. Consistent with this observation, we found that the EPG phase velocity was positively correlated with the angular velocity of the top ball (r = +0.09, Figure 2C). In the upside-down configuration, we observed that left turns were again associated with a left-to-right movement of the EPG phase in the bridge (Figure 2B, bottom, red arrows)—which in this case translates to a negative correlation between the phase velocity and the angular velocity of the top ball (r = –0.29, Figure 2C). These correlations are lower than those reported in previous studies of upright flies walking on a freely floating ball^22^, perhaps because in our setup the ball’s movements were restricted to a single (yaw) axis, as well as due to some technical aspects of how the experiments were conducted (see Methods). Because the phase velocity to ball velocity correlations in Figure 2C were rather low, we performed a second correlation analysis. Specifically, that the EPG phase moves in the same direction for a given left/right turn of the fly in both configurations was further supported by looking at the circular correlation between the EPG phase and the ball’s orientation (rather than the ball’s velocity) over two second windows (Figures 2B and 2D) (see Methods for details).

The above results argue that the relationship between flies’ egocentric yaw rotations and the EPG phase does not flip when flies are inverted relative to gravity. This finding is inconsistent with a model in which the EPG phase signals the azimuthal-heading angle.

### Using azimuthal-heading to steer in 3D

While our EPG imaging results were inconsistent with the hypothesis that the EPG phase tracks azimuthal heading, they do not completely rule out the possibility that the central complex still tracks this variable for at least two reasons. First, neuronal populations downstream of EPG cells could, in principle, transform the EPG phase into an azimuthal-heading estimate for use by the rest of the central complex. Second, flies in our imaging setup are necessarily glued to a plate and thus not holding up their own weight when upside down. It is possible, in principle, that flies cannot properly sense their orientation to gravity in this context (e.g., if they need to sense their body’s mass acting on their legs’ joint angles).

We therefore sought to employ a completely independent approach to probe how the central complex functions in 3D. Specifically, we considered how the fly’s steering system, downstream of EPG neurons, would need to function if navigational variables were signaled in a fixed reference frame defined by the earth’s horizontal plane, which we will call the *azimuthal reference frame*. Previous studies have shown that flies orient themselves along a goal direction during navigation^15^. They do so by comparing their heading estimate, derived from the activity of EPG neurons, with a goal angle signaled by the position of an activity bump expressed by a population of columnar neurons in the fan-shaped body^24^ (Figure 3A, top). A third neuronal population, PFL3 neurons^33^ (Figure 3A, bottom), compares the heading and goal angles to produce a steering signal, which is evident as a left/right asymmetry in the axonal activity of PFL3 neurons within the lateral accessory lobes (premotor centers outside the central complex)^24,25^.

**Figure 3.**
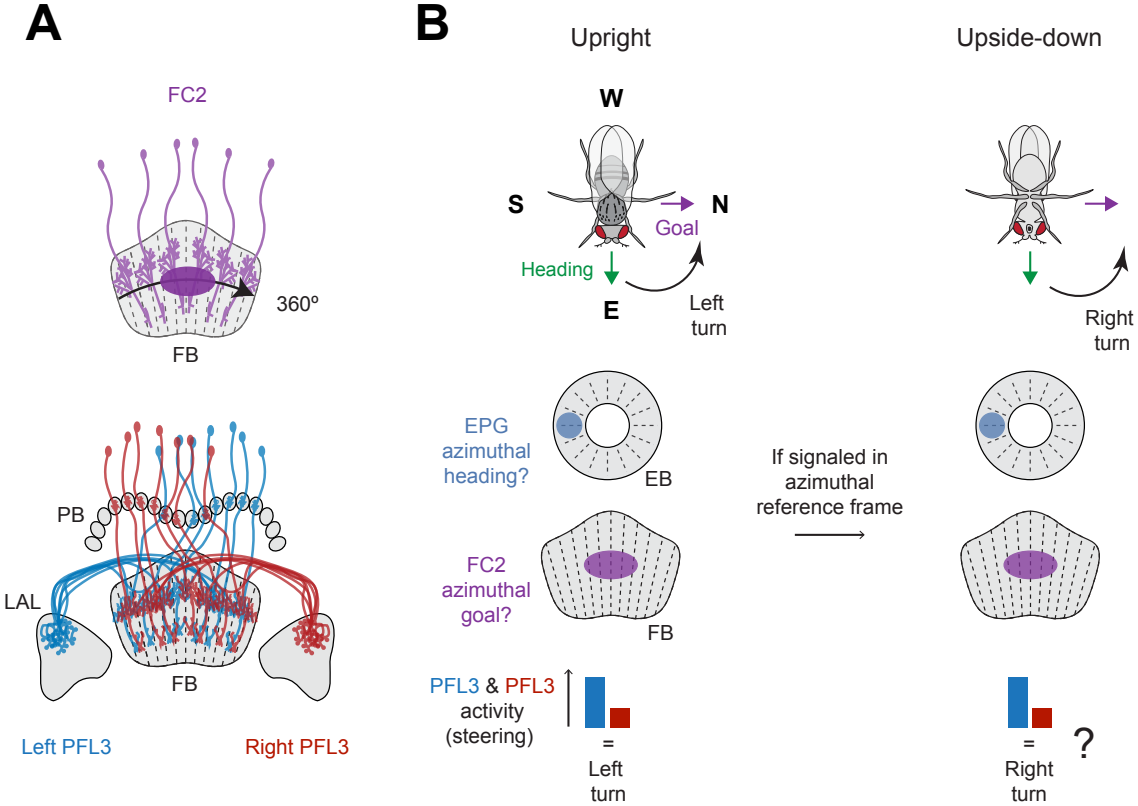
An experimental prediction of the central-complex steering system if heading and goal signals shared the same azimuthal reference frame. (A) Top: FC2 neurons are a population of columnar cells that signal a goal angle via the position of their bump of activity^24^ (purple ellipse) along the linear fan-shaped body (FB). Bottom: PFL3 neurons convert heading inputs, from the protocerebral bridge (PB), and goal inputs, from the fan-shaped body (FB), into a steering signal, evident as an asymmetry in the PFL3 output signals in the left and right lateral accessory lobes^24,25^ (LAL). **(B)** Top row: A fly has the same heading and goal angles as projected down to the earth’s plane when upright (left) and inverted (right). Middle two rows: if the EPG phase signals the azimuthal heading angle, and the FC2 phase is in the same reference frame, the EPG and FC2 bumps of activity would occupy the same position in the ellipsoid body (EB) and fan-shaped body (FB), respectively, for both scenarios. Bottom row: PFL3 neurons are expected to exhibit the same left/right asymmetry in their LAL activity (red and blue bars) for the upright and inverted scenarios depicted, since their heading and goal inputs would be the same. In upright flies, when the left (blue) PFL3 output is higher than the right (red) PFL3 output, this motivates flies to turn to the left, and vice versa. It is unknown how this asymmetry relates to turning in upside down flies.

The magnitude of this asymmetry covaries with magnitude of the fly’s steering behavior. Specifically, when PFL3 neurons with axons on the right side of the brain (i.e., right PFL3 neurons) are more active, flies tend to turn to the right and vice versa.

How would we expect the PFL3 steering signal to operate in 3D if the EPG and goal bumps were signaled in an azimuthal reference frame? Suppose a fly is aiming towards a northward goal but has turned off course such that it is heading east (Figure 3B, left). The relative position of the EPG and goal bumps generates an increase in the left-minus-right (L–R) PFL3 activity, which motivates a left turn, towards the goal angle.

Now consider the scenario in which the fly has the same heading and goal angles, but is oriented upside-down (Figure 3B, right). In a reference frame defined by the earth’s horizontal plane, the EPG and goal bumps will occupy the same positions as when upright, since the heading and goal angles are unchanged when projected down to the earth. It follows that the asymmetry in PFL3 activity is also expected to be unchanged when the fly is inverted. This is problematic since the upside-down fly must turn in the opposite direction (to its right) to align its heading with its goal. This problem would be solved if the way that L–R PFL3 asymmetry is read out to guide locomotor turns showed a state dependence on the fly’s angle to gravity. That is, when the fly is upside down, perhaps an increase in L–R PFL3 activity promotes turning right rather than turning left? We next tested this prediction.

### The PFL3 steering signal in 3D

To investigate how asymmetries between left and right PFL3 activity influence steering when flies navigate in 3D, we performed experiments in which we stimulated PFL3 neurons in freely walking flies that were either right-side up or upside down. We placed individuals within small chambers (Figures 4A and 4B) and used machine learning to track the flies’ body parts^34^ (Figure 4B, right), which allowed us to determine the flies’ heading direction (in the reference frame of the camera) and orientation relative to gravity (Figure 4C, Methods). We observed that flies spontaneously switched between walking on the floor and the ceiling of the chambers (Figure 4C and Video S1), with different individuals spending varying proportions of their time on either surface (Figure S1A).

**Figure 4.**
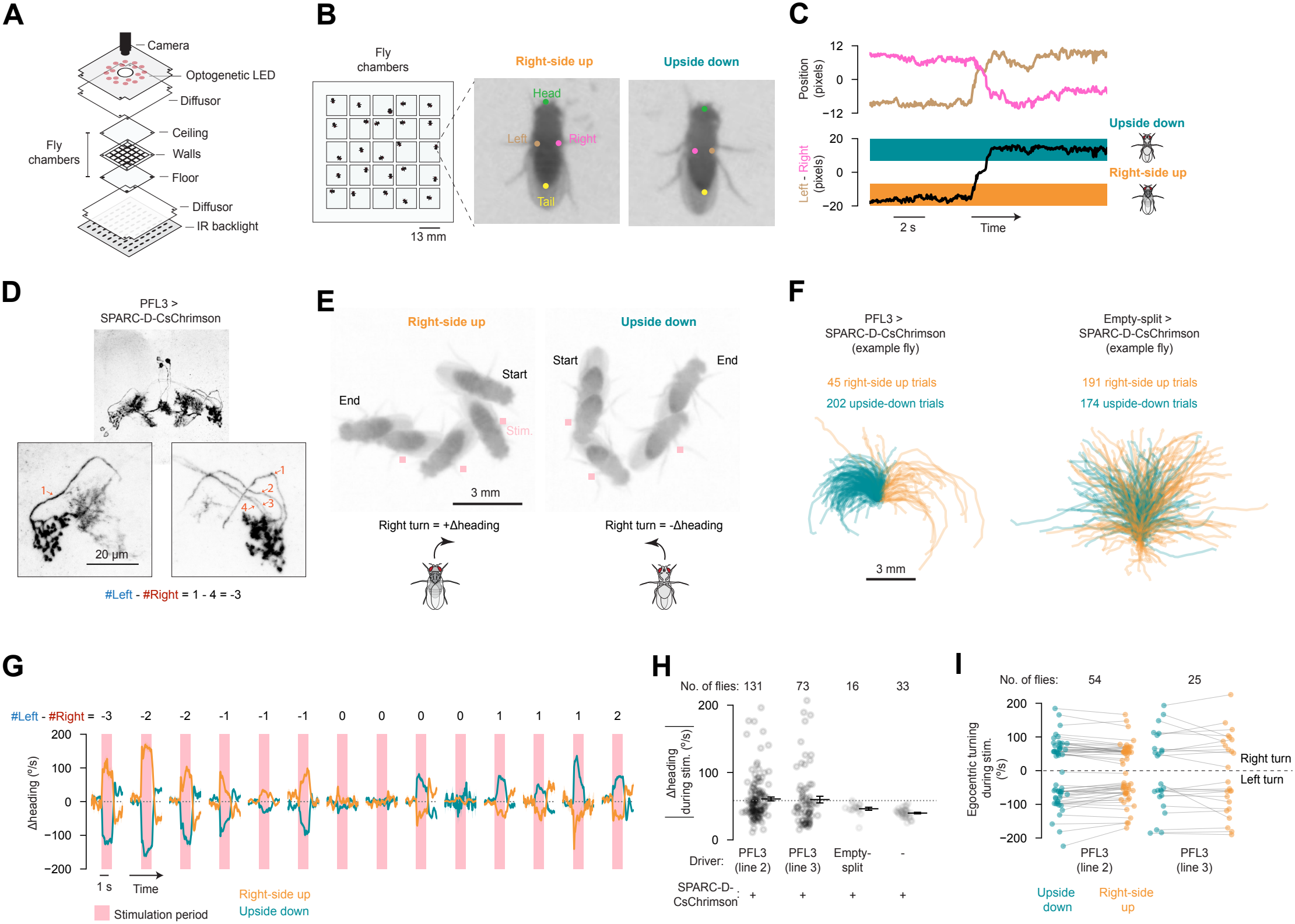
When optogenetically stimulated, the PFL3 steering signal does not exhibit a left/right flip in upside-down flies. (A) Exploded view of the experimental setup used for optogenetically stimulating PFL3 neurons in freely walking flies. **(B)** Left: A behavioral plate consists of 25 separate chambers with walls 1.6 mm high. Right: zoom-in of frames showing a fly while right-side up or upside down, along with the four body parts that were tracked. Note that the stripes on the fly’s abdomen are slightly visible when flies are right-side up (left), a feature we used when labeling frames for tracking. **(C)** The positions of the left and right side of a fly’s thorax are plotted during a moment when the fly transitioned from walking on the floor of the chamber to the ceiling. The horizontal difference between these two points (bottom) was used to determine whether the fly was right-side up (orange shading) or upside down (teal shading). **(D)** CsChrimson::tdTomato expression from an example fly in which the transgenes were driven, stochastically, using the PFL3 (line 2) driver (Methods). Insets show zoom-ins on the left and right lateral accessory lobes. Arrows show individual PFL3 neurites, which were counted to determine how many left and right PFL3 neurons were labelled. **(E)** Super-imposed frames from the fly in panel D during a trial in which the fly was right-side up (left) and upside down (right). Note that a right turn (from the fly’s perspective) corresponds to a positive change in heading when right-side up and a negative change in heading when upside down (from the camera’s perspective). **(F)** Left: 2D trajectories during the 1-s stimulation period for all trials from the example fly shown in panels D-E. Trials are color-coded based on whether the fly was right-side up (orange) or upside down (teal) during the stimulation period. Right: same but for an example control fly. Each trajectory was rotated such that the fly’s initial heading is pointed upwards. **(G)** Change in heading direction (in the reference frame of the camera) over time, averaged across all right-side up and upside-down trials for fourteen PFL3 (line 2) > SPARC-D-CsChrimson flies. Flies are sorted based on the left-right difference in the number of PFL3 neurons labeled. **(H)** Absolute value of time derivative of heading during the stimulation period, averaged across all trials, for individual experimental and control flies. Mean ± s.e.m. across flies is indicated. Dotted grey line indicates the maximum value observed across both control groups. **(I)** Mean egocentric turning velocity during the stimulation period. Only experimental flies whose mean absolute change in heading exceeded that of the maximum mean value observed in control flies, using the analysis in panel H, are plotted. Lines connect values belonging to the same fly.

To induce asymmetries in PFL3 activity, we expressed the red-shifted channelrhodopsin CsChrimson^35^ in a stochastic subset of PFL3 neurons using split-Gal4 driver lines and the SPARC expression system^36^. This approach yielded a random number of left and right PFL3 neurons labeled by CsChrimson in each fly. The difference in the number of left and right PFL3 neurons labeled in each brain varied from zero to three neurons (Figure 4D and Table S1). An example fly with more right PFL3 neurons expressing CsChrimson than left PFL3 neurons consistently turned to its right during the 1 s stimulation period, regardless of whether the fly was right side up or upside down (Figures 4D-4F, Video S2; note that an egocentric turn when right-side up corresponds to the opposite allocentric direction when upside down). We observed the same trend when examining all flies: during the stimulation period flies tended to turn towards the side of their body with the most PFL3 neurons labeled during both right-side up and upside-down trials (Figure 4G). The right-minus-left difference in the number of PFL3

neurons labeled and flies’ egocentric turning during the stimulation period were highly correlated (r=0.91). We did, however, observe one fly that consistently turned to its left despite having the same number of left and right PFL3 neurons labeled (Figure 4G, sixth column from the right). This result might be explained by differences in expression levels not captured by our counting method or off-target expression (see Methods).

We also analyzed the turning behavior from a larger number of flies (n=131), which included flies from which we did not perform immunohistochemistry, and therefore did not know how many left and right PFL3 neurons were labeled. On average, experimental flies turned more during the stimulation period than control flies that lacked the PFL3 driver (Figure 4H). About half of the experimental flies (59%) showed changes in heading that were within the range of control flies, consistent with the fact that our labeling method resulted in some flies having the same number of left and right PFL3 neurons labeled, or no PFL3 neurons labeled at all (Table S1). All flies whose absolute change in heading was above the maximum value observed in control flies (dotted grey line in Figure 4H), and therefore were more likely to be flies with an uneven number of left and right PFL3 neurons labeled, turned in the same egocentric direction during right-side up and upside-down trials (Figure 4I). We found similar results when using a different PFL3 driver line (Figures 4H, 4I, S1B and S1C).

To determine whether the relationship between asymmetries in PFL3 activity and flies’ steering behavior is fixed across other 3D orientations, we performed similar experiments, but in this case, we rotated the behavioral chambers on their side such that the floor and the ceiling of the chambers were vertical (Figure S2A). Again, we observed that experimental flies turned in the same egocentric direction during the stimulation period regardless of which surface of the chamber the fly was walking on (Figures S2B and S2C).

Our results argue that the output of the PFL3 system signals which way to turn in egocentric coordinates, independent of the fly’s angle to gravity. The absence of a flip in the relationship between PFL3 activity and the fly’s turning behavior when inverted is not easy to reconcile with the 3D azimuthal-heading model because this model requires the fly to turn in the opposite direction, for a given heading vs. goal angle offset, when upside down compared to right-side up (Figure 3B). Reversing the sign of the motor-influence of the PFL3 asymmetry (which we do not observe) would have been the natural way to achieve the expected flip, though, in principle, this remapping could also be accomplished by other modifications of central-complex signaling in the azimuthal heading framework. One option to consider is a potential flip in the sign of the heading or goal input synapses to the PFL3 system. In this scenario, even if PFL3 neurons received the same heading and goal inputs while right-side up and upside-down, the L–R asymmetry driving turns would be inverted. In practice, however, this and other mechanisms internal to the central complex face challenges in the details of how they would be implemented (see Supplementary Discussion).

Overall, our PFL3 experiments complement our EPG imaging results. In the experiments in which we recorded EPG activity (Figure 2), the tethered flies did not actively flip themselves upside down. One concern could be that flies might not register such passive, experimentally induced, rotations, leading their EPG estimate to be updated with turns as if they were still upright. Although tethered flies are expected to be able to sense their orientation relative to the constant force of gravity^37,38^, it is conceivable that the central complex also relies on cues about the direction of gravity that are absent in these experiments. In contrast, our PFL3 experiments were performed in freely moving flies that could actively reorient themselves with respect to gravity. So, if being inverted truly flipped the direction of rotation of the EPG phase, the fly’s navigation system would still have to contend with an incorrect steering signal from the PFL3 system (Figure 3B). This reasoning makes it unlikely that our EPG imaging results are an artifact of our experimental conditions.

### Viable models for EPG signals in 3D

Given how little is known about how the central complex works in three dimensions, we conclude the paper by laying out a theoretical framework for future work. In particular, we wish to highlight which hypotheses regarding the angle that the EPG phase tracks in 3D are compatible with the results described herein.

Because our experiments recording the activity of EPG neurons were done in the dark, the EPG phase likely rotated, exclusively, through integration of angular velocity signals. From 2D studies, we know that this system can integrate the fly’s yaw rotations to update the EPG phase estimate^3^, and we have a good understanding of the neural circuitry responsible for this integration^22,23,39,40^. The minimal model consistent with the data we have reported would be that this yaw integrator operates in 3D with no modifications due to changes in pitch or roll, thus ignoring the fly’s angle relative to gravity. We call this model the *local heading* model (Figures 5A and 5B).

**Figure 5.**
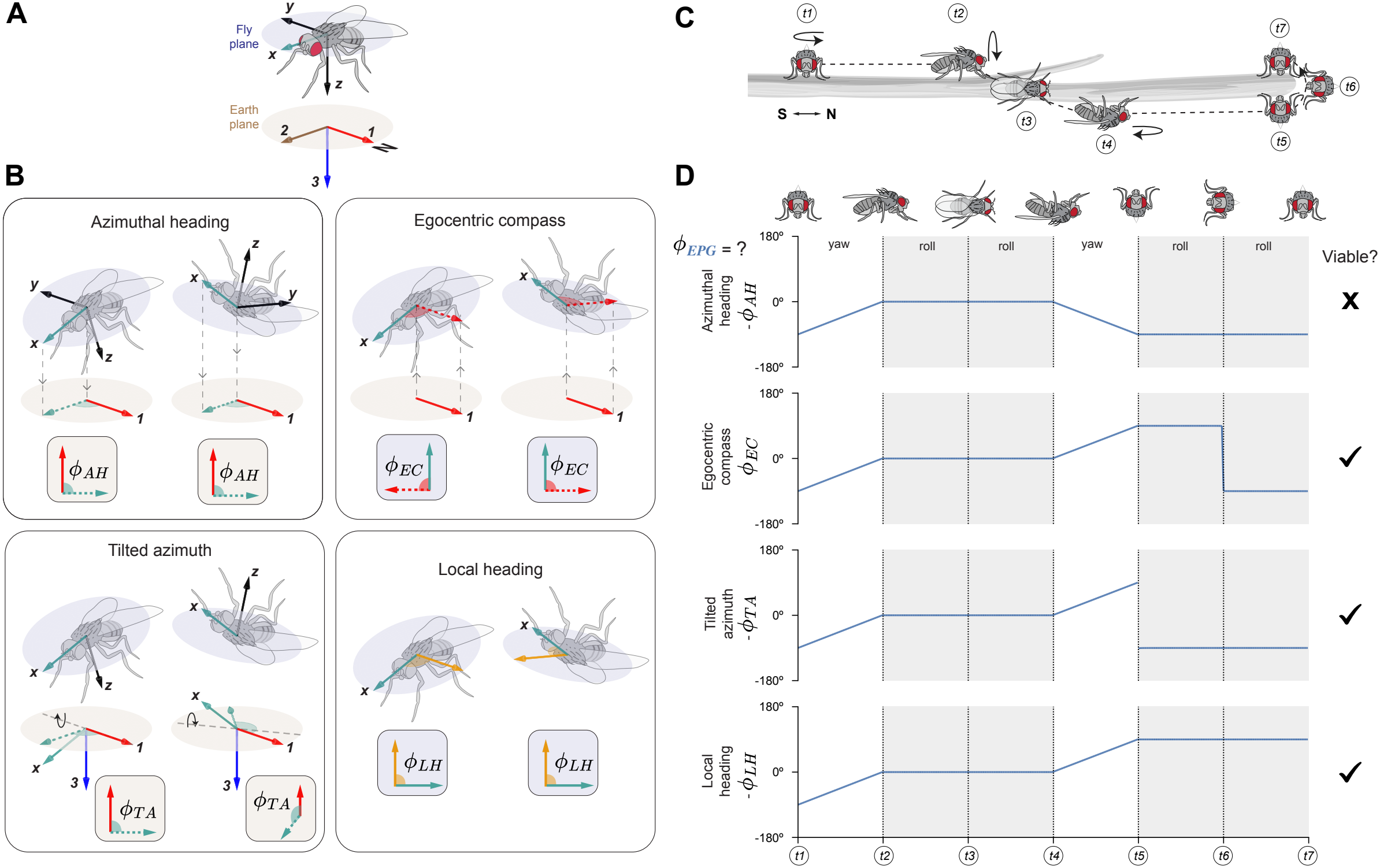
Possible models for which angular variable the EPG phase signals in 3D. (A) Top: the egocentric frame consists of the vector pointing along the fly’s dorsal ventral-axis (***z***) and the fly’s ***x***-***y*** plane (purple disk). Bottom: the allocentric frame consists of the gravity-down vector (blue arrow) and the earth-horizontal plane (brown disk); the latter is defined by the north and east vectors (red and brown arrows, respectively). **(B)** The four models considered in this paper for which angular variable the EPG phase tracks in 3D. Each quadrant graphically represents that model’s angle for two different 3D orientations of the fly. The two boxes at the bottom of each panel show a top-down view of the relevant vectors, with angles defined in clockwise positive direction from the reference vector (the solid vectors) to the signaled vector (the dashed vectors). Alternatively, angles can be measured looking up from below in a counterclockwise positive sense. Top left: the azimuthal-heading angle, *φ_AH_*, is obtained by projecting the heading vector (solid teal arrow) into the earth’s horizontal plane. The projected heading vector is shown by the dotted teal arrow. Top right: the egocentric compass angle, *φ_EC_*, is obtained by projecting the compass vector (solid red arrow) into the fly’s ***x***-***y*** plane. The projected compass vector is represented by the dotted red arrow. Note that *φ_EC_* takes on opposite values for the two orientations of the fly, in contrast to *φ_AH_*. Bottom left: the tilted azimuth angle, *φ_TA_*, is obtained by rotating the heading vector into the earth’s horizontal plane. The axis of rotation (dotted grey line) is perpendicular to the 3-axis and ***z***. This axis of rotation is the intersection of the brown and purple disks, if they were translated to share the same origin. Note that the direction of rotation is such that if the ***z*** vector was likewise rotated about this axis, it would end up aligned with the gravity vector, pointing downward. Bottom right: the local heading angle, *φ_LH_*, is referenced to a direction within the fly’s ***x***-***y*** plane (orange arrow). **(C)** A fly walking on a tree branch returns to the same initial 3D orientation through successive pairs of yaw and roll rotations. **(D)** Each model’s angle is plotted for the different timepoints of the trajectory shown in panel C, with roll rotations indicated by the shaded areas. Our experimental results are inconsistent with the EPG phase tracking the azimuthal-heading angle, but the other three angles are viable (see text). To avoid singularities, orientations are held slightly away from true inversion.

It is generally assumed that the EPG phase signals some relationship between the heading direction or vector (i.e., an arrow pointing out of the fly’s head) and a fixed direction in the world, which we call the compass direction or vector (denoted as "N” for north in our figures, although it bears no relation to Earth’s magnetic north; in fact, the compass vector may point in any direction within the earth’s plane). The azimuthal heading model assumes that the EPG phase estimates the angle between two vectors: (1) the heading vector projected down to the earth’s plane and (2) a compass vector in that same plane. In this model, the EPG phase represents this allocentric angle defined on the earth’s plane. But another option exists if, instead, the EPG phase corresponds to the angle between (1) the heading vector and (2) the compass vector projected from the earth’s plane into the reference frame of the fly. Specifically, what we call the *egocentric compass* angle is obtained by projecting the compass vector into the horizontal (anterior-posterior/left-right) plane of the fly (the purple disc in Figure 5A). Although the angles that the EPG phase tracks in the azimuthal heading model and the egocentric compass model sound like inverses of each other, they are not. This can be appreciated by noting that the heading vector does not change when the fly rolls, and thus neither does the azimuthal heading angle, which simply projects that vector to the earth’s plane. On the other hand, a roll tips the horizontal plane of the fly and, in general, changes the way that the compass vector projects into that plane, altering the egocentric compass angle. The azimuthal-heading angle corresponds to a direction in the world (e.g., the fly is heading east), whereas the egocentric compass angle corresponds to a direction relative to the fly (e.g., north is to the fly’s left). (Although we will stick to the case when the compass vector lies in the gravity-defined horizontal plane, this is not necessary; the egocentric compass concept easily generalizes to any direction for the compass vector, for example if it points toward the sun when it is above the horizon. Another convention that we will use is that a heading aligned to the compass direction corresponds to an EPG phase of zero. The EPG phase has been observed to have varied offsets relative to the direction of a sun-like visual stimulus in a virtual environment. To match experimental observations, a corresponding angular offset can be added to our definitions, either in the definition of the compass vector or in the definition of the EPG phase.)

More formally, we can describe the orientation of a fly, as in Figure 5A, using three vectors of unit length: ***x***, which is the heading vector (i.e., pointing from posterior to anterior), ***z***, which defines the fly’s dorsoventral axis and ***y***, which points to the fly’s right. These three directions, which rotate with the fly, define an egocentric reference frame. We specify the axes of a fixed allocentric, earth/gravity-defined frame as follows: axis 1 points north and defines the reference or compass direction; axis 3 points straight down, as defined by gravity; and axis 2 points east. The coordinates of ***x***, ***y***, and ***z*** in the allocentric frame are [*x*_1_, *x*_2_, *x*_3_], [*y*_1_, *y*_2_, *y*_3_] and [*z*_1_, *z*_2_, *z*_3_]. Conversely, the coordinates of the compass direction in the egocentric frame are [*x*_1_, *y*_1_, *z*_1_], and the gravity-defined downward direction has egocentric coordinates [*x*_3_, *y*_3_, *z*_3_]. This follows from the symmetry of vector projection: for example, *x*_1_ is both the projection of ***x*** onto the 1 axis and the projection of a unit vector along the 1 axis onto ***x***. Thus, *x*_1_ is both the 1-axis component of ***x*** in the allocentric frame and the ***x***-axis component of the compass direction vector in the egocentric frame.

In terms of these coordinates, the azimuthal heading angle is *φ*_AH_ = atan2(*x*_2_, *x*_1_). This angle can be obtained geometrically by projecting the heading direction vector of the fly into the horizontal plane defined by gravity (the 1–2 plane) and measuring the angle between the resulting vector and the compass direction (Figure 5B, top left). The egocentric compass angle is *φ*_EC_ = atan2(*y*_1_, *x*_1_). Geometrically, it is defined by projecting the compass direction vector into the ***x***–***y*** plane of the fly’s egocentric frame and then measuring the angle between this projected vector and the fly’s heading vector (Figure 5B, top right). Because the egocentric compass angle is referenced, in this way, to the same egocentric ***z*** axis as the turns of the fly, it does not flip its direction of rotation when the fly is inverted, unlike the azimuthal-heading angle. The EPG phase tracking this angle is thus consistent with the experiments reported here.

Another angle, which is similar to but distinct from the azimuthal heading angle, has been proposed in studies of mice and rats^8–10^. This angle has been called both the tilted azimuth^9,28^ and the dual-axis angle^8,10^, but the two are equivalent (Methods), and we will refer to them both as the tilted azimuth. To define the tilted azimuth, it is useful to go back to the definition of the azimuthal heading angle. As far as the azimuthal angle is concerned, the projection of the heading vector into the 1-2 plane can also be thought of as a rotation of the heading vector into that plane around an axis that is perpendicular to the heading vector and the 3-axis. The tilted azimuth is defined by a rotation that also brings the heading vector into the earth-horizontal 1-2 plane, but in this case the rotation is around an axis that is perpendicular to ***z*** and to the 3-axis (Figure 5B, bottom left).

Equivalently, the tilted azimuth can be defined by rotating the allocentric reference frame, around this same axis, until ***z*** and the gravity down vector are aligned, and then measuring the angle of the fly’s heading vector in this tilted allocentric frame, hence the name tilted azimuth.

In terms of the coordinates of ***x***, ***y*** and ***z*** and the azimuthal heading angle, the tilted azimuth angle is given by *φ*_TA_ = *φ*_AH_ − atan2(*y*_3_, *x*_3_) + atan2(*y*_3_, *x*_3_*z*_3_). When the fly is upright or close to upright, *z*_3_ ≈ 1, the last two terms in the definition of *φ*_TA_ cancel, meaning that the tilted azimuth angle is identical to the azimuthal heading angle in the upright orientation. When the fly is inverted, *z*_3_ ≈ -1, and these two terms combine to cause the tilted azimuth angle to change in a direction opposite to the azimuthal heading angle (Methods), making it consistent with our data.

To explore the properties of the angles we have introduced, we computed their values for a fly rotating as in Figure 1D, except that we added a final roll maneuver that returns the fly to its original 3D orientation (Figure 5C). Figure 5D shows the value of the EPG phase for each model’s angle. Note that we introduce a minus sign for the azimuthal heading, tilted azimuth and local heading angles because they are equal to the negative of the EPG phase. This minus sign is not needed for the egocentric compass angle because it is defined as a compass- rather than a heading-related angle. In this way, a left turn when the fly is upright corresponds to a positive change in the EPG phase for all models (Figure 5D, *t1* to *t2*), as observed experimentally^3,22,23^. As mentioned previously, the azimuthal heading angle is not affected by roll, and it reverses its direction of rotation under inversion, so it changes by 90° during the first yaw and by -90° during the second, upside-down yaw (Figure 5D, top row). It is this reversal of yaw rotations that makes this angle incompatible with our data. The local heading angle is also insensitive to roll, but it integrates both yaw rotations, when the fly is upright and upside down, in the positive sense, making it compatible with our data (Figure 5D, bottom row). However, this sequence points to a problem in using the local heading as a global navigational signal (which is why we call it local). Although, at the end of this sequence, the fly’s orientation is identical to when it started, the local heading angle, which started at -90°, has shifted to +90°.

The egocentric compass and the tilted azimuth angles change by +90° during both yaw rotations in Figure 5C (middle rows), which makes them compatible with our data, but they also return to their starting value of -90° at the end of the sequence, making them globally consistent. For the egocentric compass in this example, the compensatory -180° shift occurs as a jump when the ventral-dorsal ***z*** axis of the fly aligns with the compass direction (halfway through the second roll rotation, *t6* in Figure 5D). Recall that the egocentric compass is defined by projecting the compass direction into the **x**-**y** plane of the fly. When the compass vector is perpendicular to this plane, the egocentric compass angle is not defined. The jump seen in Figure 5D is due to this singularity in the definition of the egocentric compass. If we had chosen a sequence for which this alignment did not occur, the -180° adjustment would still take place, but it would involve a continuous change (Figure S3A).

The tilted azimuth angle also has a discontinuous 180° jump, but in this case the singularity occurs when the fly is inverted, after it has finished its inverted yaw (*t5* in Figure 5D) (The singularity would have started at *t4* and been evident during the entirety of the yaw rotation, and not just at the end as shown, if the fly were perfectly inverted; so we oriented the fly slightly away, less than 1 degree, from the fully inverted position for this figure). Although the azimuthal heading angle does not jump in Figure 5D, it too has singularities (it is singular when the heading vector aligns with the 3-axis).

In defining the local heading angle, we noted that, whatever angle the EPG neurons signal, it must have been computed, in the experiments we report, by integration of angular velocity signals. We illustrate here how this can be done for the egocentric compass angle. Specifically, if the angular velocities for yaw, pitch and roll are *ω_z_*, *ω_y_* and *ω_x_*, respectively, then the following differential equation defines how the egocentric compass angle is computed via angular integration,

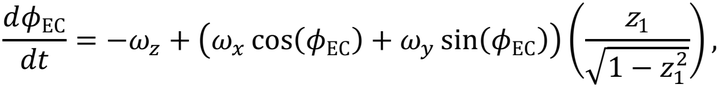

as shown in the Methods. The local heading angle is determined by integrating only the first term on the right side of this equation, i.e., exclusively through the fly’s yaw rotations (although with a + rather than a – sign). The factor involving *z*_1_ can be determined directly (without integration) if the fly can sense the downward vector defined by gravity (Methods). Such a role for gravity in keeping track of the fly’s orientation in 3D seems plausible. It has long been known that flies respond behaviorally to changes in their angle to gravity^41^, although exactly how flies detect this variable and how it is signaled in the brain are still being worked out^37,38^. How the fly’s angular integration circuitry—which has been characterized only during yaw rotations^22,23^—could incorporate pitch and roll rotations also remains to be determined, though the neural circuitry provides potential paths^33,40^. Gravity could also play a role in computing the tilted azimuth angle. This angle can be computed by integrating two rotations: (1) rotation of the fly’s dorsal-ventral axis around the gravity axis and (2) rotation in yaw, which is why the tilted azimuth is also referred to as the dual-axis model^8^.

## Discussion

Columnar neurons in the central complex exist in populations that tile their target structures, either left-to-right (protocerebral bridge and fan-shaped body) or around the circumference (ellipsoid body). This anatomy defines a coordinate system in which directions in the world map onto specific locations within each structure. Each columnar population expresses a localized bump of activity, and the bump’s position within the structure indicates an angle within the coordinate system. Our results argue that the coordinate system used by the EPG cells around the ellipsoid body is not that of an allocentric, azimuthal heading system, where the top of the ellipsoid body always means "north", for example, independent of the fly’s angle to gravity. Instead, the EPG coordinate system may be referenced to a compass direction in the world projected into the egocentric reference frame of the fly, or adherent to the tilted azimuth description of the heading direction. Alternatively, in the dark, the EPG phase may simply keep track of the fly’s yaw rotations and be unaffected by the orientation of the fly relative to gravity, resulting in the local heading angle.

These three models make distinct predictions about how the EPG bump of activity should behave during pitch and roll rotations (Figures 5D, S3A and S3B). Although our imaging setup enabled us to record EPG neuron activity from flies that are upside down (Figure 2A), it did not allow us to image as the flies were actively experiencing pitch and roll rotations. Technical advances that make imaging flies continuously throughout rotations in gravity possible will be essential for distinguishing among the different models. Nevertheless, the egocentric compass, the tilted azimuth and the local heading models all carry important implications for how the central complex functions, which we now discuss.

### Tracking remembered directions in 3D

Sensory information is transformed from many body-referenced coordinate systems (head, legs, etc.) into a navigationally relevant coordinate system in the fly central complex. (In the following discussion, we will assume that the EPG system creates a singular "central-complex coordinate system", which all downstream columnar cells adhere to, but it is also possible that one or more modified coordinate systems are built from the EPG scaffold, a notion that will require further work to test.) One benefit of a common central-complex coordinate system is that a goal angle can be stored as a stable bump of activity, without having to update its position when the fly performs a yaw turn. What happens, though, when the fly pitches or rolls? The azimuthal-heading model would not require adjusting how a goal direction is signaled following a rotation in pitch or roll (Figure 3B), but it would require changing how that signal is mapped onto motor actions to achieve the goal, a feature that was not supported by the consistent direction of turning evoked by asymmetrically stimulating PFL3 cells (Figure 4). In contrast, the local heading, egocentric compass and tilted azimuth models all require varied adjustments to the goal signal conveyed to the steering system to support continuous goal tracking during 3D maneuvers. Figure S3C shows how a goal signal would need to be adjusted for each of these models to generate a correct steering signal upon a 180° inversion, for example. With the egocentric compass model, the goal signal requires a mirror flip around the axis defined by *φ*_EC_ = 0°, whereas in the local heading model and the tilted azimuth model, the goal signal needs to be remapped as a function of both the fly’s heading and the nature of the inversion (through pitch or roll).

One difficulty with thinking about how the fly’s goal system handles pitch and roll rotations is the lack of field or laboratory descriptions of goal-directed behavior in 3D in *Drosophila*. Unlike with honeybees, where a vector communicated in a waggle dance on a vertical hive can be readily translated to a goal direction along the earth’s plane^42–44^, it remains unclear which spatial navigation variables the *Drosophila* central complex ought to keep track of during 3D maneuvers. It therefore remains unclear which spatial navigation variables the fly central complex ought to keep track of during 3D maneuvers. A fly’s environment is likely to constrain, and maybe even simplify, the task of navigating in 3D. For example, a fly walking on the surface of an object is not free to rotate and translate in all directions. Attempting to navigate towards a remembered azimuthal-goal direction might make little sense when displacements along horizontal directions are not possible, such as when a fly walking on a horizontal surface encounters a vertical wall. In addition, visual information might be used to intermittently correct the fly’s goal signal, when available. To fully understand how the fly’s goal system functions in 3D will require developing tasks in which flies navigate towards a goal across rotations in 3D.

Nevertheless, it is useful to perform some thought experiments about 3D navigation. Imagine that a fly begins walking across a convoluted surface heading northward, that is, in the compass direction. If the EPG bump position signalled azimuthal heading and the fly held its EPG bump at a consistent angle of zero while it walked over the surface, its path, projected onto a flat horizontal surface, would be a straight line. In contrast, if the EPG phase signals the egocentric compass angle, and the fly does the same thing, its path will not be straight in this sense. However, by following this strategy the fly will travel northward at the fastest possible rate for a given walking speed, faster than if it used the azimuthal heading direction (Methods). A path defined by holding a zero tilted azimuth angle will neither be straight nor maximally efficient at moving northward. This thought experiment reveals one benefit for the system adhering to the egocentric compass model.

### Using sensory landmarks to update the EPG phase in 3D

In our discussion about which angle the EPG phase tracks, we focused on integration of self-motion cues and gravity. However, the EPG phase can also be controlled by sensory landmarks^3,18,19,21^, such as the position of the sun^45^, which provide direct information about a fly’s orientation. Here we speculate on how such sensory information could update the EPG bump position, without integration, in the context of 3D movements. Below, we will use “direct visual cues” or “visual landmark information” as shorthand for sensory cues that can set the EPG phase directly. These contrast with cues that must be integrated to inform the EPG phase, such as proprioceptive and vestibular cues, as well as optic flow, which is visual but reports the fly’s rotation rate rather than its absolute orientation.

EPG neurons receive visual landmark information via ring neurons^33,46^. Plasticity between ring and EPG neurons is thought to create a direct map between visual scenes and the angular estimate carried by the EPG system^18,20,47–49^. In principle, an accurate map can be learned if there is a one-to-one relationship between the fly’s orientation and the corresponding image detected by the fly’s visual system. For a fly navigating in 2D, this will be true provided that the visual scene does not have rotational symmetries about the vertical axis. However, in 3D, the situation is more complex because symmetries in the visual scene involving other dimensions need to be considered, and there is a many-to-one relationship between scenes and the angle the EPG phase reports (regardless of which coordinate system the EPG phase is reported in). More generally, whether an accurate map can be formed will depend, not only on which symmetries are present in the visual scenes commonly experienced by flies, but also the receptive field properties of ring neurons by which these scenes are detected and the plasticity rules that allow self-motion to guide learning.

For simple configurations of landmarks, such as a tall vertical bar or a distant bright point like the sun, an EPG system that only integrates rotations in yaw could guide learning of a visual map during yaw rotations that is nevertheless accurate across 3D rotations. Thus, one possibility is that the EPG neurons act as a local heading system in the dark but as a more sophisticated compass in the light when visual landmarks are present. Such a compass is likely to have at least one feature shared by the egocentric compass model. When a fly rolls around a heading that is not parallel to the compass direction and passes through an inverted orientation, the visual landmark defining the compass direction flips suddenly from being on one side (right, for example) to the other (left, for example). The egocentric compass angle makes a similar jump, but the tilted azimuth, which was designed, in part, to avoid this singularity, does not. If such a flip in visual direction causes a corresponding change in the EPG phase, this would be a strong indication that it is signalling an egocentric compass angle rather than a tilted azimuth.

An EPG system that reports an egocentric compass angle, rather than a local heading angle, in the dark could act as a more sophisticated training system for sensory guidance. In this case, the self-motion driven system could guide learning during arbitrary 3D rotational motions. Thus, learning would not be restricted to yaw rotations in fixed planes; a fly’s pitch and roll rotations, as well as the fly’s orientation to gravity, could also be used to determine how the EPG phase is updated to guide sensory learning. In this case, we would expect yaw, pitch and roll rotations of the fly in three dimensions to get integrated in a useful way to inform plasticity between EPG neurons and ring neurons as is already known for yaw in 2D^22,23^.

When complex scenes are used as direct-visual cues for the EPG phase, the ring neuron-to-EPG weights may not generalize well to other planes (for example, a complex scene viewed upside down may have little relation to what is seen right-side up). In these situations, the EPG system may rely on multiple learned visual maps, each associated with a different local plane, stored in parallel and retrieved when the fly switches planes through rotations in pitch or roll. In this way, the central complex could employ multiple reference frames that are stitched together as a fly moves through the world, with the caveat that it may be difficult to align these distinct frames for use in navigation towards a fixed goal.

### Comparison with mammalian navigation systems

Recordings of head-direction cells in rats^8,10^ and mice^9^ have been analyzed to support the proposal that they encode the tilted azimuth (i.e., dual axis) angle. It would be interesting to compare the tilted azimuth and egocentric compass using these data. One difference between the heading system of flies and rodents is that head-direction cells in mice^9^ and rats^29^ have been observed to lose their tuning upon inversion, whereas we observed that EPG neurons expressed a clear bump of activity when flies were upside down (Figure 2B).

Recordings from the Egyptian fruit bat presubiculum argued for a toroidal model of head-direction^2^. In this model, the bat’s orientation is encoded by the position of a bump of activity on a torus, with one direction on the torus representing an azimuthal angle and the second representing the inclination of the bat’s heading relative to the horizon (allocentric elevation). The azimuth angle on the torus differs slightly from the azimuthal-heading angle described here; in our notation, it is the azimuth of the vector ***y*** rather than the heading vector ***x*** (because of the need for the signal to not change, or have a singularity, during pitch rotations in their models by comparison to roll rotations in ours). More importantly, if a bat crawling on the ceiling of a cave turns to its left, the toroidal model predicts that the bump of activity on the torus rotates in the opposite direction from when the bat turns left when right-side up. In contrast, we observed that the direction of rotation of the EPG bump of activity is the same for upright and inverted flies (Figure 2), suggesting that the central complex does not implement a toroidal model of head direction like the one proposed for bats. Recent neural measurements in actively flying bats suggest that these animals commonly restrict flight to a single plane and may signal spatial location variables within this local context^50^. This can be viewed a positional analog of our local heading option.

That the navigation systems of distantly related species all appear to make compromises in how they compute and signal orientation in 3D may reflect limitations in how nervous systems have evolved to deal with the complexities of rotations in 3D space without restricting ethological navigational abilities.

## Data and code availability

Processed data for functional imaging and free behavior experiments, as well as immunohistochemistry stacks, are available at https://doi.org/10.5281/zenodo.21266644. Behavioral videos and .`siff` files are available upon request.

Code for data analysis and producing figures are available at https://github.com/MaimonLab/UpsideDownPaper.

## Acknowledgments

The authors thank Thomas Mohren and James Ryu for developing code for tracking flies’ centroids, Victoria Parache for assisting with counting PFL3 neurons from immunohistochemistry images, Itzel Ishida and members of the Maimon lab for feedback and Sofiya Garkot for helpful input on the modeling. Research reported in this manuscript was supported by an R35 grant from the National Institute of Neurological Disorders and Stroke (R35NS132252) to G.M. and NINDS/CRCNS grant R01NS143142 (L.F.A.). S.C.T. was supported by a Helen Hay Whitney Foundation Postdoctoral Research Fellowship and a Kavli Foundation postdoctoral fellowship. G.M. is a Howard Hughes Medical Institute Investigator.

## Author contributions

P.M.P. and G.M. conceived the project, with input from S.C.T. and L.F.A.. J.W. and S.C.T. developed the preparation for imaging flies upside down. S.C.T. collected and analyzed the data for functional imaging experiments, with input from P.M.P. and G.M.. P.M.P. developed the experimental setup for optogenetically stimulating freely walking flies with input from J.W.. P.M.P. collected and analyzed the data of freely walking flies and performed the associated immunohistochemistry, with input from S.C.T. and G.M.. L.F.A. developed the mathematical frameworks, with input from P.M.P., S.C.T. and G.M.. P.M.P. wrote the first draft of the paper, L.F.A. added the theory sections and S.C.T. and G.M. performed edits with P.M.P. and L.F.A..

## Declaration of generative AI and AI-assisted technologies in the writing process

During the writing process, some of the authors used large language models for generating suggestions on how to improve the clarity of certain passages. The authors reviewed and edited all text and take full responsibility for the content of the published article.

## Methods

### Fly husbandry and stocks

Flies were reared on standard cornmeal-agar-molasses food in a 12-hour light-dark cycle incubator at 25°C. For optogenetic experiments only, fly vials were kept in a tray covered with a blue gel filter (Rosco, Tokyo Blue) and eclosed flies were transferred to food containing 400 μM all-trans retinal. All behavioral experiments were performed on 2 to 5-day old female flies. All imaging experiments were performed on 2 to 10-day old female flies.

To image EPG neuron activity, we used +/+; UAS-tdTomato (attP40)/+; UAS-jGCaMP7f (VK00005) / R60D05-Gal4 (attP2) flies. To stimulate PFL3 neurons, we used either nsyb-phiC31/+; VT000355-AD/UAS-SPARC2-D-CsChrimson::tdTomato; VT037220-DBD/+ or nsyb-phiC31/+; R27E08-AD/UAS-SPARC2-D-CsChrimson::tdTomato; VT037220-DBD/+ flies. For control flies, we used +/+; UAS-SPARC2-D-CsChrimson::tdTomato; +/+ or nsyb-phiC31/w^-^; empty-AD/UAS-SPARC2-D-CsChrimson::tdTomato; empty-DBD/+.

| Stock | Source | Identifier |
|---|---|---|
| VT000355-AD ∩ VT037220-DBD<br>(PFL3 line 2) | Mussells Pires et al. 2024,<br>Bloomington Drosophila Stock Center | RRID: BDSC_606873 |
| R27E08-AD ∩ VT037220-DBD<br>(PFL3 line 3) | Mussells Pires et al. 2024,<br>Bloomington Drosophila Stock Center | RRID: BDSC_606872 |
| empty-AD ∩ empty-DBD | Bloomington Drosophila Stock Center | RRID: BDSC_79603 |
| UAS-SPARC2-D-CsChrimson::tdTomato | Rachel Wilson,<br>Bloomington Drosophila Stock Center | RRID: BDSC_84143 |
| nsyb-phiC31 | Thomas Clandinin,<br>Bloomington Drosophila Stock Center | RRID: BDSC_606050 |
| R60D05-Gal4 (EPG line) | Bloomington Drosophila Stock Center | RRID: BDSC_39247 |
| UAS-tdTomato (attP40) | Bloomington Drosophila Stock Center | RRID: BDSC_32222 |
| UAS-jGCaMP7f (VK00005) | Bloomington Drosophila Stock Center | RRID: BDSC_79031 |

### Preparation of flies for two-photon microscopy

Flies were tethered to custom plates used for *in vivo* two-photon microscopy in behaving *Drosophila* similar to those described in Mussells Pires *et al.*, 2024, pitching the head forward and down 50-80° as in previous work to expose the protocerebral bridge. The sides of the thorax, approximately halfway between the anterior and posterior ends, were also glued to the plate to stabilize the imaging preparation. We removed the cuticle in air by gently cutting the periphery of the posterior cuticle of the head with sharpened forceps and removing one large piece of cuticle, taking care not to break the surface tension maintaining the hemolymph over the brain. The same sharp forceps were then used to remove the large trachea obscuring the brain.

We used a single-hair brush to apply a small droplet of optical adhesive (Norland Optical Adhesive, NOA 60) to the back of the fly’s head and body to create a watertight optical window, after which we smoothed the surface of the adhesive to create as flat an interface as possible to minimize optical aberrations during imaging. The adhesive was cured using a UV light source (Opticure, LED-200) in short bouts with repeated rests in between because prolonged heat from the curing adhesive would kill flies and a single UV exposure bout was insufficient to cure the adhesive and create a water-impermeable seal. Each fly was exposed to 5 seconds of UV light, followed by 2-5 minutes without UV light to allow recovery, for 5-10 cycles. Flies were then imaged with a 16x/0.8 NA Nikon objective on a modified Thorlabs Bergamo II (with hardware modifications described below and software modifications to be described in an upcoming publication).

### Experimental setup for two-photon microscopy in right-side up and upside-down flies

Flies walked on one of two, axially connected, ∼6 mm diameter foam balls (Last-A-Foam, FR-4618). The two balls were joined through their centers by a ∼1.8" long 0.015" diameter tool steel pin (McMaster 93757A106, pointed at both ends), inserted using a custom 3D-printed guide to ensure concentric insertion of the pin. The pin ensured that the two balls always rotated in tandem. During experiments, the two connected balls were vertically oriented and placed in a custom ball holder (described next), which allowed them to both rotate freely, with minimal friction. The fly was placed on the top ball for right-side up walking and the bottom ball for upside down walking (Figure 2A).

The ball holder was a ∼1.34"-long aluminum cylinder, with attachments. At the top, there was concave ∼6.25 mm diameter bowl which floated the top ball via air flow delivered from a 0.04” hole at the base of the bowl, running along the cylinder’s axis and out the bottom. At the bottom of the cylinder, the hole was enlarged and tapped, and another aluminum piece was screwed in and sealed with an O-ring. This piece contained a jewel bearing with a 0.019” hole (Swiss Jewel, R48.90) aligned with the cylinder’s axis. The pin that connected the two balls passed through this bearing to limit air flow out the bottom and allow the pin to spin freely with low friction. The bottom ball was located below the base of the ball holder, held only by the pin to the top ball (Figure 2A). To deliver air flow into the device, we drilled a side hole into the narrow channel, ∼0.9" from the top of the holder. This side hole was tapped and attached an air source, via a screwed in Luer connector. The top ball had black spots made with a Sharpie Fine Point permanent marker, which facilitated a modified version of the FicTrac software, as in Mussells Pires *et al*., 2024, to track its orientation over time. We used a Chameleon camera (Teledyne FLIR, CM3-U3-13Y3M) to track the ball’s orientation at 120 Hz. The airflow rate through the Luer Lock fitting was maintained between 0.3 and 0.5 liters per minute.

We used a Tiltable Objective Mount (TOM) (Scientifica) to rotate the objective 180° on our two-photon microscope. Whereas this mount was designed to mount to a Scientifica microscope, we manufactured an adaptor plate that allowed us place it on a Thorlabs Bergamo II two photon microscope. The ergonomics of the TOM prevented the use of a piezoelectric objective device, which meant that we could not perform fast *z*-scanning during these experiments. As a result, our imaging data were acquired in a single plane at 512 pixels and 256 lines, a zoom factor of 10x, and at a rate of ∼30 Hz.

Head-fixed flies with optical windows, as described above, were placed with their legs resting on either the top or bottom ball using micromanipulators and cameras for precise positioning. For upright imaging, a small drop of water was placed on top of the optical window and the microscope objective was slowly lowered onto the droplet for imaging. For inverted imaging, a small drop of water was placed on the end of the objective and the objective was slowly raised to the fly’s optical window for imaging. In both cases, we used epifluorescence of the GCaMP under a 490-nanometer blue LED (Thorlabs, LED4D067) to ensure the protocerebral bridge was approximately in focus before switching to two-photon imaging. After several minutes of imaging, flies were then flipped into the opposite configuration (i.e., upright from inverted).

We used Milli-Q ultra-pure water as the immersion medium over the fly’s brain in these imaging experiments, reasoning that the UV-glue window would prevent the water from leaking into the head cavity and creating osmotic stress. However, we noticed that flies would commonly behave poorly after ∼30 minutes during these experiments, often dying after 30-60 minutes. Two flies were excluded due to their health deteriorating over the course of the experiment. We have not observed death of this sort in later work with these windows when we used physiological saline as the immersion medium. We have also replicated the observations reported in Figure 2 with physiological saline (data not shown), and do not believe that this issue qualitatively impacts the findings in Figure 2.

### Calcium imaging

Calcium imaging data were collected using a modified Thorlabs Bergamo II with hybrid detectors (Becker-Hickl HPM-100-40) to allow for fluorescence lifetime imaging. The detector signal was fed into a PicoQuant MultiHarp 150 4P in T3 mode for digitization into photon-count and arrival-time data. Fluorescence excitation was elicited using an 80 MHz Coherent Chameleon Ultra II Ti:Sapphire femtosecond pulsed laser tuned to 920 nm. Each excitation pulse was detected with a photodiode (PicoQuant TDA 200), which generated the sync signal for lifetime imaging. The MultiHarp data stream was read into a modified version of ScanImage 2021 (detailed in an upcoming publication) to allow control of the microscopy components and the creation of quantitatively accurate imaging frames from photon arrival time data. Data were saved in a custom `.siff` file format, and can be read using custom libraries to produce `numpy` arrays in `Python` (https://github.com/maimonlab/siffpy) or `NDArray`s in `Rust` (https://github.com/maimonlab/corrosiff).

We imaged the GCaMP signal of EPG neurons. The population activity of EPG neurons yields a localized packet or "bump" of activity in the ellipsoid body, whose position around the circle, or phase, we sought to estimate. We imaged EPG axonal activity in the protocerebral bridge rather than EPG dendritic activity in the ellipsoid body, because the bridge is more superficial and its shape is better suited to single-plane imaging. The bump’s phase in the ellipsoid body can be readily interpreted from the bridge activity, as described previously^22^.

The protocerebral bridge imaging data were segmented into glomeruli using a custom `Python` package `FourCorr` (https://github.com/maimonlab/fourcorr), which clusters nearby pixels based on their correlations and consistency with responding to a latent circular variable. Because our imaging configuration prevented fast volumetric scanning, using `FourCorr` was helpful to produce estimated phases for each of the identified glomeruli. The data were segmented into glomeruli with phases {*φ_n_*} with *n* ∈ {1,2, … , *N*}, *N* ≤ 16. The fluorescence within each glomerulus was summed to produce

a fluorescence value *F_n_*(*t*) which was used to compute 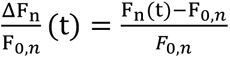 where F_0,*n*_ is the 5^th^ percentile magnitude value of glomerulus *n* across time. Each fluorescence time series was smoothed using a forward and backward passes of a low-pass Butterworth filter of order 2 (using the `scipy` tool `sosfiltfilt`) with a cut-off frequency of 4 Hz to produce the timeseries dF_n_(t). These data were used to compute the EPG phase value by taking a population vector average of the glomerular activity pattern for each frame, as follows: 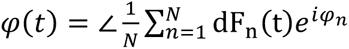.

The FicTrac heading data was first unwrapped and then smoothed with the same 4 Hz cut-off order 2 Butterworth filter as the fluorescence data before being re-wrapped into a variable *θ*(*t*). We interpolated the phase estimates *φ*(*t*) at the same timestamps as the heading data and computed a mean rolling circular correlation between *φ*(*t* + Δ*t*) and *θ*(*t*) over the timescale *τ* based on the Fisher circular correlation as follows: Define the variables 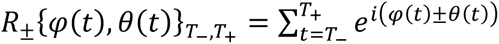 a running sum that grows in magnitude if *φ* and *θ* co-vary (*R*_–_) or anti-covary (*R*_+_) up to magnitude *T*_+_ − *T*_–_ during the interval *t* ∈ [*T*_–_, *T*_+_]. Then we define the lagged mean rolling circular correlations for a given rolling window width *τ* and lag Δ*t*:

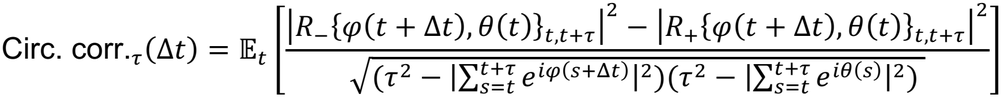

This produces a rolling measure that, for each bin of width *τ*, was >0 if *φ*(*t* + Δ*t*) and *θ*(*t*) tended to rotate together, 1 if they matched each other perfectly, <0 if they tended to rotate in opposite directions, and -1 if they perfectly anti-covary. This measure accounts for the fact that, in darkness, *φ* and *θ* will tend to drift (and so not be correlated), but on short timescales they may be expected to move in a consistent direction. For each fly, we picked the lag for which the absolute value of the mean across time of this short timescale correlation was maximized (typically ∼100 milliseconds) and plotted this rolling circular correlation for a window width of 2 seconds in Figure 2 after applying an additional 10 second boxcar filter to the rolling circular correlation.

We also plotted the Pearson correlation between the EPG phase velocity and the rotational velocity of the fly, as in previous work (Green *et al.* 2017). This measure was computed by taking *φ*(*t*) and *θ*(*t*) as above, computing 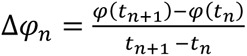 and Δ*θ_n_* = 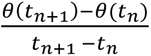, and then reporting the Pearson correlation between Δ*φ_n_*_+Δ*t*_ and Δ*θ_n_* using the Δ*t* which maximized the mean rolling short-timescale circular correlation as above.

### Experimental setup for optogenetic experiments in freely walking flies

A behavioral arena consisting of a 5 x 5 grid of square chambers (each 13 mm x 13 mm x 1.6 mm) was created by stacking three layers of laser-cut clear acrylic, forming the floor, walls and ceiling of the chambers. The behavioral arena was placed inside a light-tight enclosure and was backlit with infrared LED strips shining through a diffusor. An additional LED strip circumferentially surrounding the chambers provided illumination from the sides.

Optogenetic stimulation was delivered from above the chambers with red LEDs (Cree LED, XLamp XP-E2 Red) mounted with diffusing lenses (Carclo, 10509). A second diffusor was placed in between the optogenetic LEDs and the chambers in order to make the illumination as uniform as possible. For all optogenetic experiments we used a light intensity of approximately 32 mW/cm^2^. The LEDs were driven by BuckPuck LED drivers (LEDdynamics) and their intensity was controlled using an Arduino device via serial commands sent from a Linux computer.

Videos were recorded at 30 Hz using a 4.2 MP FLIR Grasshopper camera (Teledyne FLIR, GS3-U3-41C6NIR-C) fitted with a Fujinon lens (HF12.5SA-1). A long-pass filter (Midwest Optical Systems, LP800-49) was used to filter out optogenetic stimulation light. The image resolution was approximately 26 pixels per mm. Videos were saved to the same Linux computer used to control the LEDs.

### Protocol for optogenetic stimulation

The day before an experiment, cold-anesthetized flies were placed into the free walking chambers (one fly per chamber) and left overnight at room temperature to recover.

Rarely, a fly would not survive this procedure, in which case it was discarded from subsequent analysis. Experiments lasted 1 hour and consisted of approximately 400 stimulation trials. The stimulation light was on for 1 s during each trial and was off for 8 s in between trials.

For a subset of flies, we performed a second experiment in which the enclosure was rotated by 90° such that the floor and the ceiling of the chambers were oriented vertically (Figure S2). The chambers were kept in place by affixing the arena to the bottom diffusor with Velcro tape. Figure S2 shows data from the 90° rotated chambers and includes flies that contributed to the right-side up and upside-down data in Figures 4H and 4I.

### Immunohistochemistry

In optogenetic stimulation experiments, we used the SPARC system to stochastically express transgenes in PFL3 cells. For a subset of experimental flies, we dissected out their brains at the end of the experiment and performed immunohistochemistry to quantify how many left and right PFL3 neurons were labeled by the CsChrimson::tdTomato fusion protein (PFL3 line 2: 14 brains, PFL3 line 3: 10 brains). Immunohistochemistry was performed as described previously^24^ using the following antibodies. We used rabbit anti-DsRed (Takara, #632496) to detect CsChrimson::tdTomato and mouse anti-Bruchpilot (DHSB, nc82) to stain neuropil. For secondary antibodies we used goat anti-rabbit Alexa Fluor 488 (Invitrogen, A11034) and goat anti-mouse Alexa Fluor 633 (Invitrogen, A21052).

Images were acquired using a Zeiss LSM780 confocal microscope. For each brain we acquired three separate *z*-stacks: one of the central complex with both lateral accessory lobes, and two zoomed-in stacks, one for each lateral accessory lobe. To display maximum *z*-projections of the imaging stacks in Figures 4 and S1, the intensity of each image was rescaled separately.

### Quantifying left and right PFL3 neurons

To quantify how many left and right PFL3 neurons were labelled by CsChrimson::tdTomato, we manually inspected confocal stacks of stained brains and counted the number of neurites that projected from the fan-shaped body to the left and right lateral accessory lobes, separately. Two experimenters independently counted the neurites, one blind to the genotypes and one not blind. For 19/24 brains the two experimenters agreed on the numbers. For the other 5 brains, a consensus decision was reached on the answer that is most likely to be correct, based on further discussions and consideration. We were careful not to include in our tallies the neurites of PEG or PFL1 neurons, two central complex cell types that we observed in some of the brains. In addition, we occasionally noticed faint neurites that appeared to project to the lateral accessory lobes but whose identity we could not determine due to their weak expression. The number of PFL3, PEG and PFL1 neurons counted in each brain are reported in Table S1. All of the confocal stacks for this dataset are available online (see *Data and code availability*).

### Analysis of data from freely walking flies

Videos were first corrected for fish-eye distortion caused by the lens of the camera. The position of the centroid of each fly within the arena was tracked using a basic object tracking algorithm. We then used the machine-learning software Animal Part Tracker^52^ to track four body parts of each fly: the head, the tip of the abdomen (or “tail”) and, the right and left sides of the thorax. We used the Deep Convolutional Network (DeepLabCut) model within the Animal Part Tracker software. To train the model, we labeled 495 fly instances taken from 8 videos. During labeling, the orientation of a fly could be determined by the appearance of the fly’s abdomen (the stripes on a fly’s abdomen are not visible when it is walking on the ceiling of the chamber), which helped us correctly identify the left and right side of the thorax. The fly’s heading direction was defined by the vector pointing from the tail to the head.

#### Algorithm for classifying flies’ orientation relative to gravity

We used the following procedure to automatically determine whether flies were oriented right-side up or upside down. First, we rotated the coordinates of the fly’s body parts such that the head was always pointed up in the 2D image. We then calculated the difference between the horizontal position of the left and right side of the thorax. If this value was greater than 7 pixels (where ∼26 pixels equal 1 mm), the fly was classified as right-side up; if it was less than -7 pixels, the fly was classified as upside down. Frames with intermediate values, which often corresponded to a fly that was oriented sideways, were left unclassified and represented less than 2% of all frames. The same procedure was used for experiments in which the chambers were rotated by 90°. In this case, a value above 7 corresponded to flies walking on the vertical surface furthest from the camera, whereas a value below -7 corresponded to flies walking on the vertical surface closest to the camera. The cut-off of ±7 pixels was selected because it produced highly accurate classifications (see below). Because the distributions of the horizontal difference between the left and right thorax overlapped for frames that a human annotator labeled as right-side up or upside down, this cut-off resulted in a small number of frames being left unclassified in which flies were in reality right-side up or upside down. We preferred this conservative approach over introducing misclassified frames.

To estimate the accuracy of our classification method, we randomly selected 100 classified frames and compared the labels generated by the algorithm with labels assigned by a human annotator. The accuracy, computed as the proportion of correctly classified frames, was 100%.

### Trial-based analyses

For analyses in Figures 4, S1 and S2, trials were grouped based on flies’ orientation during the stimulation period. We excluded trials in which flies switched their orientation during the stimulation period or had frames that were unclassified since in these trials the fly’s egocentric turning direction is ambiguous. In other words, the fly’s predicted orientation had to be the same across all frames of the stimulation period for a trial to be included. This criterion resulted in approximately 10% of all trials being excluded.

In Figures 4H, 4I and S2C, we excluded flies that experienced fewer than 5 trials in either orientation. In Figure 4I we only plotted flies whose absolute turning velocity during the stimulation period was above the maximum value observed in controls, as described in the text.

### Angle definitions and properties

The orientation of an animal can be described by its heading vector **x**, its dorsoventral vector **z** and a vector **y** = **z** × **x** that points to its right. All of these vectors have unit length. We denote the components of these vectors along three world-fixed coordinate axes by subscripts 1, 2, 3 (i.e., *x*_1_, *x*_2_, *x*_3_). Note that the coordinate of the axes we have called 1, 2, 3 in the egocentric frame are [*x*_1_, *y*_1_, *z*_1_], [*x*_2_, *y*_2_, *z*_2_], and [*x*_3_, *y*_3_, *z*_3_], respectively.

#### Definitions of the angles

We define here five angles: local heading, azimuthal heading, egocentric compass, dual axis and tilted azimuth. The local heading angle *φ*_LH_ is simply the integral of the yaw angular velocity,

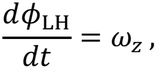

where *ω_z_* is the angular velocity for yaw rotations around the **z** axis. Pitch and roll rotations have no effect on this angle. The other angles are defined by

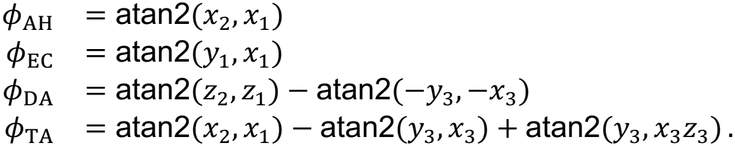

*Equivalence of φ_DA_ and φ_TA_*

In the following, all equalities are understood to be mod 2*π*. *φ*_DA_ can also be written as

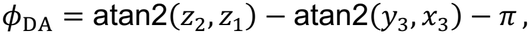

and, using the rule for combining atan functions, the difference between *φ*_DA_ and *φ*_TA_ can be written as

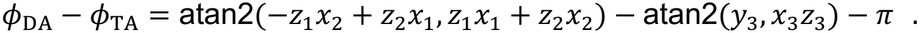

Because **z** × **x** = **y**, −*z*_1_*x*_2_ + *z*_2_*x*_1_ = −*y*_3_, and because **z** ⋅ **x** = 0, *z*_1_*x*_1_ + *z*_2_*x*_2_ = −*x*_3_*z*_3_. Thus,

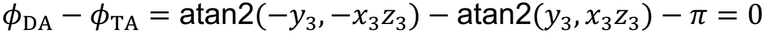

so, the angles *φ*_DA_ and *φ*_TA_ are the same.

#### Tilted azimuth for the inverted orientation

The tilted azimuth angle is potentially singular when the fly is either upright or inverted, that is when *z*_3_ = ±1. However, when *z*_3_ ≈ 1

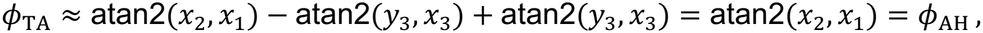

so the upright singularity can be avoided. In a precisely inverted orientation, *φ*_TA_ is not defined, but we can approach the inverted position arbitrarily closely to obtain an expression for it as a limit. In the upside-down orientation, with 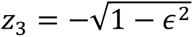, *z*_1_ = *ϵ*cos(*θ_z_*) and *z*_2_ = *ϵ*sin(*θ_z_*), to first order in *ϵ*, we find

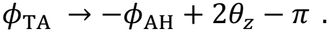

The azimuth heading and egocentric compass angles also have singularities, which occur when *x*_3_ = ±1 or *z*_1_ = ±1, respectively.

#### Integrating the egocentric compass angle from motion and gravity cues

If the rotations of the fly are specified by angular velocities *ω_x_*, *ω_y_*, and *ω_z_*, which correspond to roll, pitch and yaw around the corresponding **x**, **y**, and **z** egocentric axes, respectively,

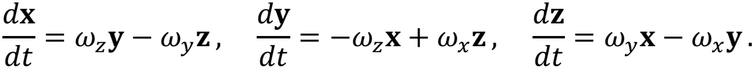

A differential equation for determining *φ*_Ec_ = atan2(*y*_1_, *x*_1_) can be derived from these equations by taking derivatives of the atan2 function to obtain

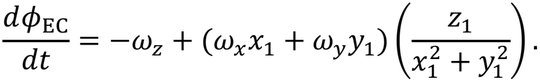

Using 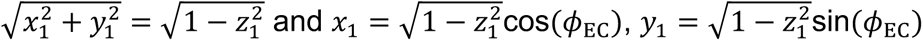, this becomes

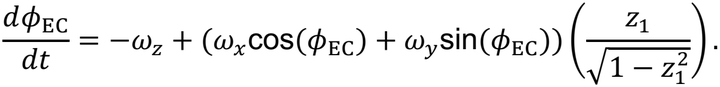

The factor involving *z*_1_ in this equation can be determined by using gravity sensing: in the egocentric coordinate system, the gravity-down vector is [*x*_3_, *y*_3_, *z*_3_]. Because [*x*_1_, *y*_1_, *z*_1_] and [*x*_3_, *y*_3_, *z*_3_] are orthogonal, *z*_1_ = −(*x*_1_*x*_3_ + *y*_1_*y*_3_)/*z*_3_. so

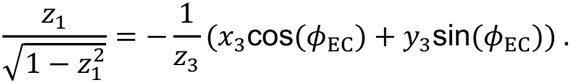

#### Paths across an undulating surface

On an undulating surface, the normal vector to the surface determines and fixes **z**, but the fly is free to move in any direction within the plane perpendicular to **z**. If it chooses to hold *φ*_AH_ = 0, this makes *x*_2_ = 0, which means that the projection of **x** into the horizontal 1-2 plane is along the 1 axis. Thus, the fly’s motion projected into this plane will be along the 1 axis. If, instead, the fly holds *φ*_EC_ = 0, this implies *y*_1_ = 0. Because *x*_1_^2^+ *y*_1_^2^ + *z*_1_^2^ = 1, *y*_1_ = 0 and *z*_1_ is fixed, this means that *x*_1_ is as big as it can be, so the projection of the fly’s motion along the 1 axis will be maximal.

## Supplementary Information

Video S1

Video showing several instances of a fly transitioning from right-side up to upside down or vice versa.

Video S2

Video of a PFL3 line 2 > SPARC-D-CsChrimson fly and of an empty-split > SPARC-D-CsChrimson showing three stimulation trials per fly. The red square in the top right corner indicates when the stimulation light is on.

Table S1

Number of left and right PFL3 neurons, PFL1 neurons and PEG neurons counted in each confocal stack of PFL3 line 2 > SPARC-D-CsChrimson and PFL3 line 3 > SPARC-D-CsChrimson brains.

## Supplementary Discussion

When considering how the fly’s steering system could function if heading and goal angles were signaled in the reference frame defined by the horizontal plane of the earth, we noted that a change in the mapping between these signals and the fly’s motor behavior would be required for the fly to turn towards its goal when inverted (Figure 3B). Our stimulation experiments suggest that such a remapping does not occur downstream of PFL3 neurons, since we did not observe a left/right flip in the turning behavior driven by their activity (Figure 4). However, it is conceivable that a sign flip could occur upstream of the PFL3 neurons such that they would exhibit the correct asymmetry in activity when the fly is upside down. One possibility to consider is a change in the sign of the heading or goal synapses to PFL3 neurons.

PFL3 neurons receive monosynaptic inputs from EPG neurons in the protocerebral bridge, and also receive disynaptic inputs from EPG neurons via glutamatergic local interneurons, called Δ7 neurons^1–3^. In *Drosophila*, glutamate can act both as an excitatory and as an inhibitory neurotransmitter depending on the type of receptor expressed post-synaptically^4,5^. Perhaps unsurprisingly then, in the protocerebral bridge,

Δ7 cells are known to have both inhibitory and excitatory postsynaptic effects; some downstream cell classes, for example, express sinusoidally shaped activity bumps that are in-phase with the EPG phase––consistent with Δ7 inhibition––and others express sinusoidally shaped activity bumps that are 180° out of phase with the EPG phase–– consistent with Δ7 excitation^3,6,7^. Similarly, it is possible that the postsynaptic effect of glutamate release from Δ7 cells onto PFL3 neurons could flip sign according to the fly’s orientation to gravity (via a fast-acting, gravity-angle-dependent neuromodulator, for example), which would implement a mathematical sign flip in the heading angle input to PFL3 neurons. In the fan-shaped body, PFL3 neurons receive goal-angle inputs from FC2 neurons^1^, which are predicted to be cholinergic^8^, a typically excitatory neurotransmitter. PFL3 neurons receive many other inputs in the fan-shaped body that have not yet been functionally characterized and thus, it is also conceivable that a sign flip in the goal-input to PFL3 neurons could be achieved, if needed, in this circuitry.

To understand why a sign flip in either the heading or goal inputs to the dendrites of PFL3 neurons could generate an appropriate steering signal in the axon terminals of PFL3 cells, consider that when a fly is upright, the PFL3 left-minus-right activity is approximately equal to sin(*G* − *H*), where *G* and *H* are the fly’s goal and heading angles in the azimuthal reference frame^9,10^. Then, the correct steering signal when the fly inverted is −sin(*G* − *H*), which is equal to shifting either the heading or goal angle by 180°: −sin(*G* − *H*) = sin(*G* − *H* + *π*). In this way, shifting the phase of either the heading or goal bump of activity by 180° would yield an appropriate steering signal when the fly is upside down. Furthermore, because the heading and goal inputs to PFL3 neurons are approximately sinusoidal, shifting either of these signals by 180° is akin to inverting the signal such that the most active neurons would become the least active neurons, and vice versa. A sign flip of the heading or goal synapse accomplishes the same thing, which is why such a flip could yield a suitable steering signal.

Two points deserve emphasis for any sign-flip mechanism that preserves goal-directed navigation in upside-down flies. First, the sign flip of synapses carrying goal or heading signals would need to be specific to PFL3 synapses. PFL3 neurons are not the only recipients of heading and goal signals in the central complex and flipping the sign of either of these signals could be problematic for the function of other downstream neurons. Indeed, PFL2 neurons share similar heading and goal inputs as PFL3 neurons^1^ and also output an error signal that adjusts the fly’s locomotor behavior^10^. But unlike PFL3 neurons, the PFL2 output signal is mirror-symmetric around the goal, and its effect is to urge flies to turn more strongly when their heading is 180° opposite from the goal. As such, the PFL2 output signal does not require any adjustment when the fly is inverted, and one would expect that flipping either the heading or goal input to PFL2 neurons would have the undesirable effect of making flies turn away from their goal. A postsynaptic mechanism, where PFL3 glutamate receptors alter their physiology based on the fly’s orientation to gravity, could implement the necessary specificity without demanding any changes in Δ7 synaptic release. Second, this model carries an underlying assumption that Δ7 neurons track the fly’s azimuthal heading at all times, including when the fly is upside down. This assumption means that in upside-down flies, the Δ7 bumps must rotate across the bridge in the *opposite direction* from that in a right-side-up fly for the same egocentric turn (contrary to what we observed in EPG neurons). A mechanism that implements such an inversion in the direction of rotation, and not just a 180° offset, would also need to be implemented.

To summarize, there exists a scenario in which the bumps of activity in Δ7 neurons track the fly’s azimuthal heading, independently of whether the EPG phase follows the fly’s azimuthal heading, and the sign of the Δ7-to-PFL3 synapse (or the sign of some goal input to PFL3 neurons) flips such that the PFL3 neurons signal the fly to turn towards its goal when upside down. While we cannot formally exclude this possibility, we believe that the biological plausibility of such a scenario is rather low given the abovementioned requirements.

---

**Figure S1.**
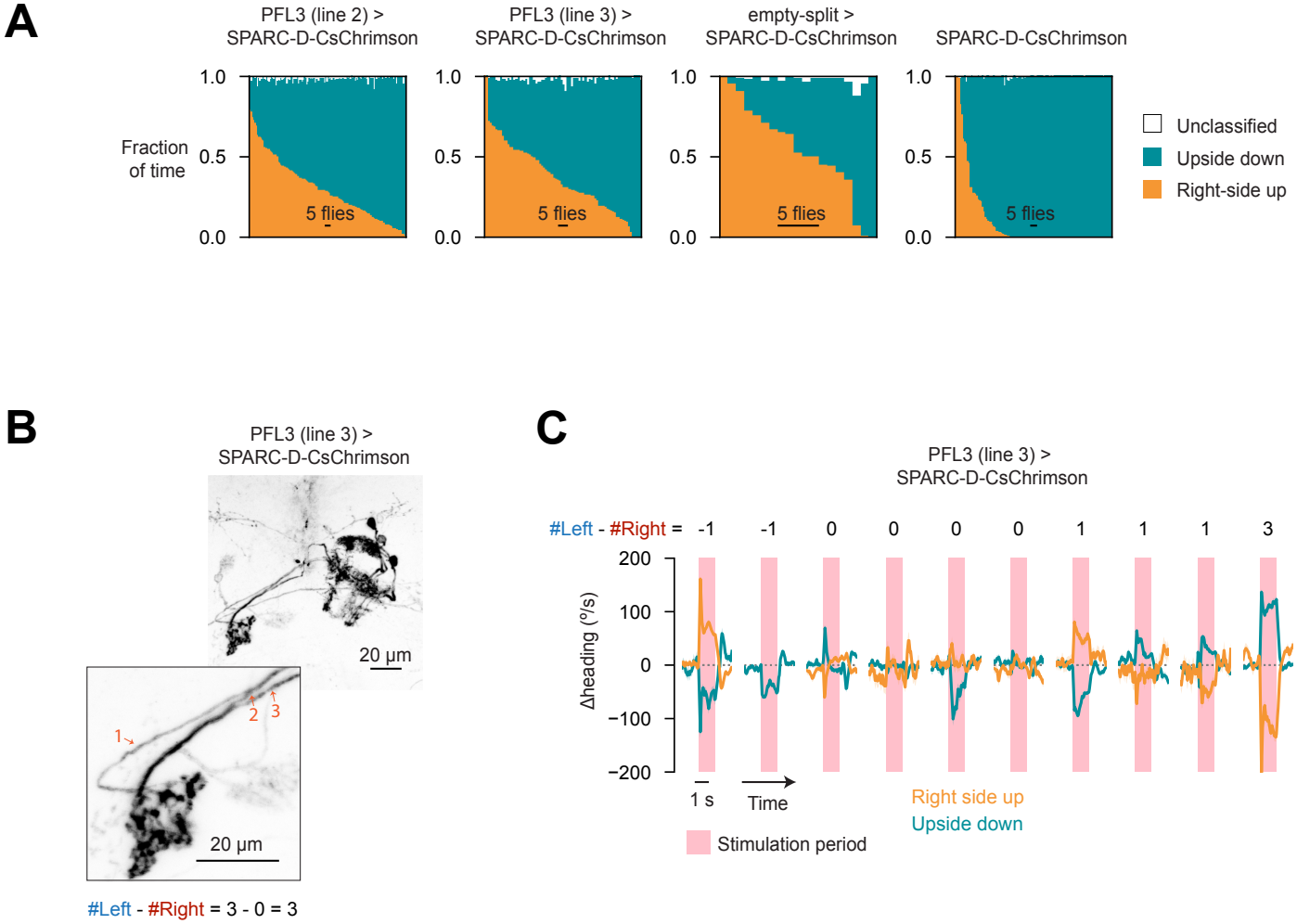
Additional analyses of PFL3 stimulation experiments. (A) Fraction of time spent right-side up (orange) and upside down (teal) for all four genotypes used in this study. In each plot, columns represent individual flies. For intermediate orientations, such as when flies were oriented sideways, our classification method was more prone to error, so we considered these orientations as unclassified (white). Unclassified orientations accounted for less than 2% of time, likely because the low ceilings of our chambers discouraged flies from walking on the walls. **(B)** CsChrimson::tdTomato expression from the brain of an example PFL3 (line 3) fly. Inset shows the left lateral accessory lobe with the neurites from three PFL3 neurons marked by the arrows. This fly had no PFL3 neurons labeled on the right side of the brain. **(C)** Mean change in behavioral heading plotted over time for ten PFL3 (line 3) > SPARC-D-CsChrimson flies. This is the same plot as shown in Figure 4, but for a different PFL3 neuron driver line. Flies are ordered based on the left-right difference in the number of PFL3 neurons counted in the immunohistochemical stain of each brain (numbers at the top of each plot). Note that one fly turned in the opposite direction than expected based on the left-right difference in the number of PFL3 neurons that were counted (fourth column from the right).

**Figure S2.**
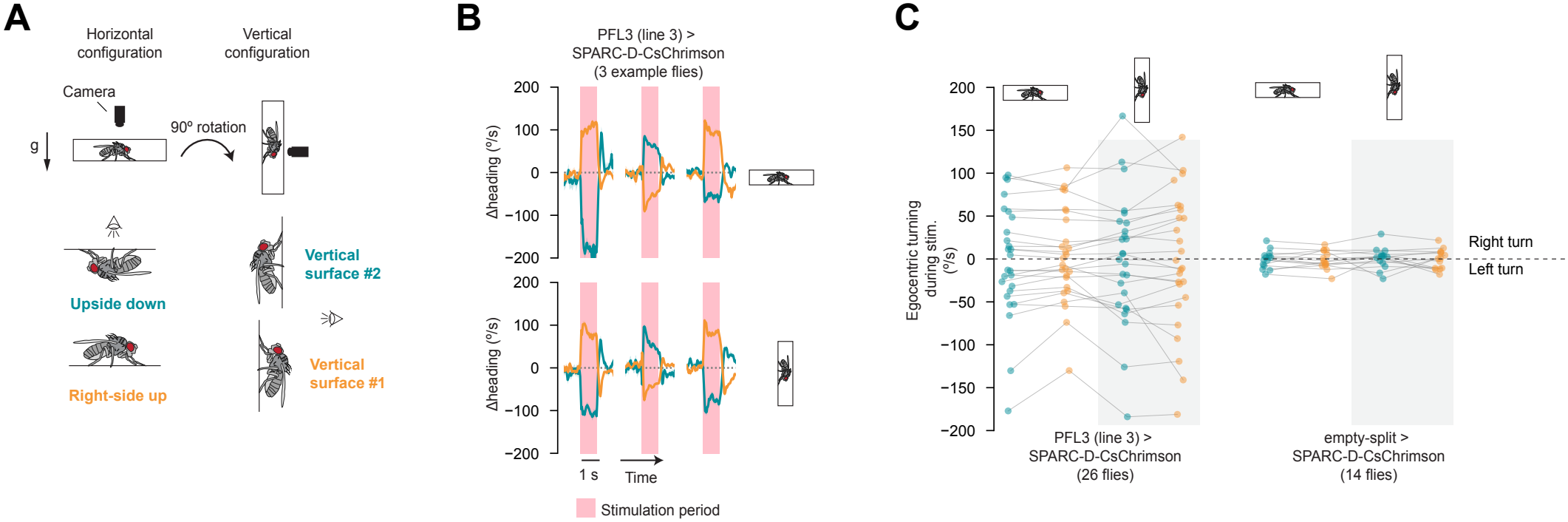
The relationship between PFL3 output and egocentric turning behavior is not distinguishably different in flies walking on horizontal and vertical surfaces. (A) Experimental protocol for stimulating PFL3 neurons in flies walking on either horizontal or vertical surfaces. A positive change in heading means a rightward turn in the reference frame of the camera, in both the horizontal and vertical configurations. The teal color represents flies that are on the surface of the chamber that is closest to the camera (i.e., flies that are upside-down or on vertical surface #2). Flies walking on the surface that is furthest from the camera (i.e., flies that are right-side up or on vertical surface #1), are depicted in orange. **(B)** Change in heading plotted over time for three example flies (columns) in the horizontal (top) and vertical (bottom) configuration. **(C)** Left: egocentric turning velocity during the stimulation period for individual experimental flies. Each dot represents the mean across all stimulation epochs associated with the same orientation (color) and configuration (horizontal: left two columns, vertical: right two columns). Lines connect values belonging to the same fly. Right: same but for control flies. Note that control flies displayed a tendency to turn in the same egocentric direction across different orientations (albeit with smaller turning magnitudes), consistent with flies having an idiosyncratic turning bias^48^ in these arenas.

**Figure S3.**
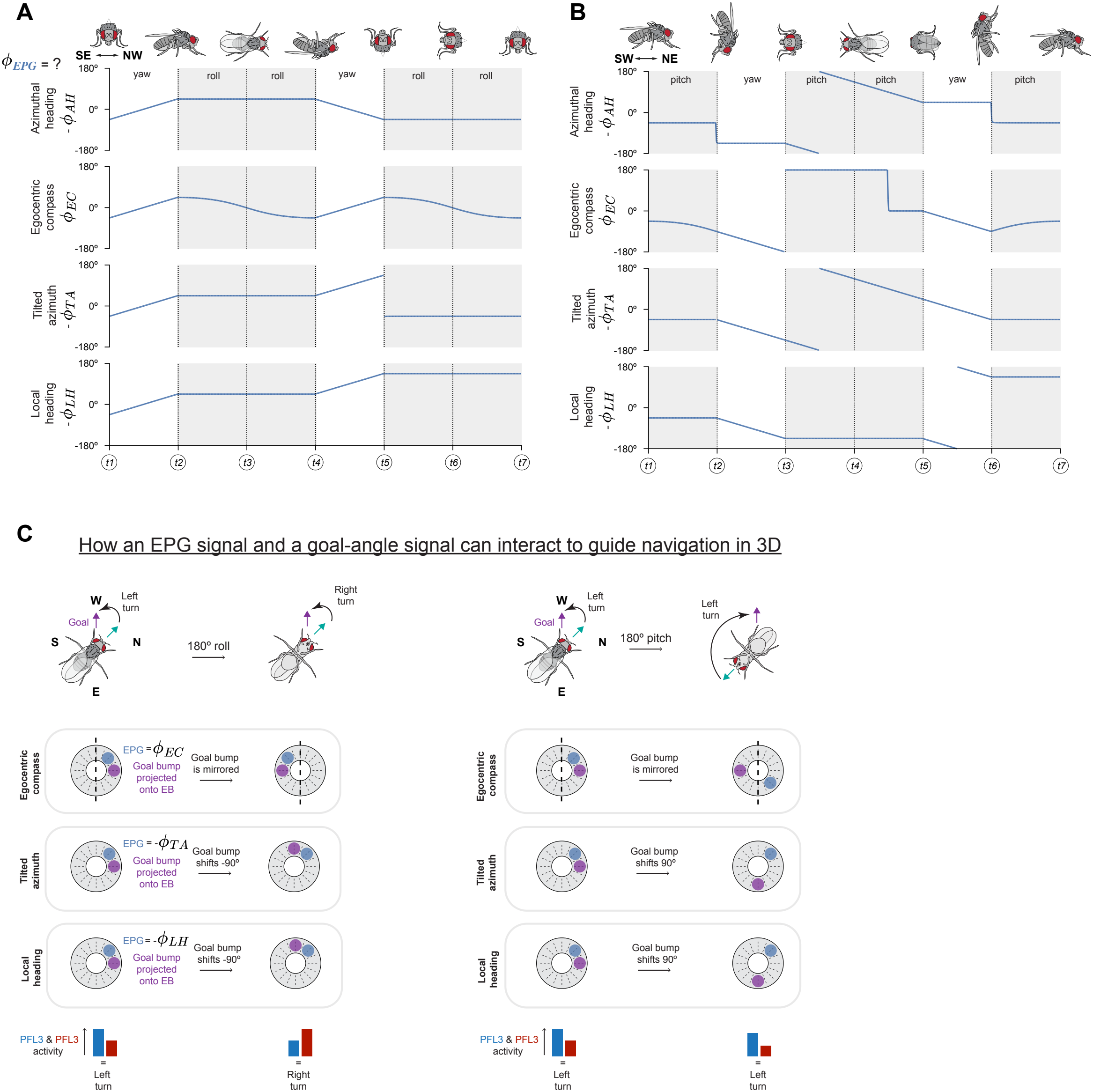
Models for how the EPG phase updates during varied 3D maneuvers and for how an EPG signal and a goal-angle signal can interact to guide goal-directed navigation in 3D. (A) Each model’s EPG phase angle is plotted during the same series of rotations depicted in Figure 5D, but in this case, the fly is initially facing 45° from north (i.e., north-east). **(B)** Same as panel A, but for a sequence of pitch and yaw rotations. To avoid singularities, orientations are held slightly away from true inversion. **(C)** Left: When a fly inverts via roll (top row), the EPG phase would be updated differently according to which angle it tracks (middle three rows). For the PFL3 neurons to generate the correct steering signal (bottom row), a bump of activity signaling the fly’s goal angle would need to remap differently depending on which angle the EPG phase tracks. For clarity, the goal signal is depicted in the ellipsoid body (EB), although goal signals have only been observed^24^, or argued to exist, in the fan-shaped body. In the case of a local heading or a tilted azimuth model, the goal bump rotates 90° counter-clockwise in this particular scenario, but, more generally, would be updated according to *φ_LH_* or *φ_TA_* and the fly’s egocentric rotation. For the egocentric compass model, the rule for updating the goal bump is somewhat simpler. The goal angle flips sign upon inversion such that the goal bump is mirrored about the axis defined by *φ_EC_* = 0° (thick dotted line). We have arbitrarily chosen this axis to correspond to the midline of the ellipsoid body, but this axis could adopt a different anatomical orientation and need not be the same across flies or across time in a given fly (i.e., it might remap). Right: same as left but for a 180° pitch rotation. Note, to avoid the singularity in the tilted azimuth angle when the fly is inverted, pitch and roll rotations were taken to be slightly more or less than 180°. Also note that the purple bump indicates how a goal angle would be signaled to the PFL3 system and not necessarily the coordinate system in which a goal angle is stored in memory. It is conceivable that the fly stores goal angles in a classical allocentric coordinate frame (i.e., following the azimuthal heading model), but that these signals are then switched to a new coordinate system to communicate goal signals to the PFL3 system to motivate steering.

**Table_S1:**

| **genotype** | **exp_name** | **fly_id** | **CX_file** | **left_LAL_file** | **right_LAL_file** | **n_left_PFL3** | **n_right_PFL3** | **PEGs** | **PFL1s** | **Notes** |
|---|---|---|---|---|---|---|---|---|---|---|
| **nsybPhiC31_VT000355_VT037220_SPARC_D_CsChrimson** | 2024_07_08_experiment_01 | 1 | 2024_07_15_0001.lsm | 2024_07_15_0003.lsm | 2024_07_15_0002.lsm | 2 | 4 | 1 | 0 |  |
| **nsybPhiC31_VT000355_VT037220_SPARC_D_CsChrimson** | 2024_07_08_experiment_01 | 2 | 2024_07_15_0004.lsm | 2024_07_15_0006.lsm | 2024_07_15_0005.lsm | 3 | 2 | 2 | 0 |  |
| **nsybPhiC31_VT000355_VT037220_SPARC_D_CsChrimson** | 2024_07_08_experiment_01 | 3 | 2024_07_15_0007.lsm | 2024_07_15_0009.lsm | 2024_07_15_0008.lsm | 1 | 1 | 0 | 0 |  |
| **nsybPhiC31_VT000355_VT037220_SPARC_D_CsChrimson** | 2024_07_08_experiment_01 | 4 | 2024_07_15_0010.lsm | 2024_07_15_0012.lsm | 2024_07_15_0011.lsm | 1 | 4 | 0 | 0 |  |
| **nsybPhiC31_VT000355_VT037220_SPARC_D_CsChrimson** | 2024_07_08_experiment_01 | 5 | 2024_07_15_0013.lsm | 2024_07_15_0015.lsm | 2024_07_15_0014.lsm | 1 | 1 | 1 | 0 | There is a long neurite in the left LAL whose identity could not be determined (possible a PFL1) |
| **nsybPhiC31_VT000355_VT037220_SPARC_D_CsChrimson** | 2024_07_08_experiment_01 | 6 | 2024_07_15_0016.lsm | 2024_07_15_0017.lsm | 2024_07_15_0018.lsm | 2 | 0 | 1 | 0 |  |
| **nsybPhiC31_VT000355_VT037220_SPARC_D_CsChrimson** | 2024_07_08_experiment_01 | 7 | 2024_07_15_0019.lsm | 2024_07_15_0021.lsm | 2024_07_15_0020.lsm | 2 | 1 | 1 | 0 |  |
| **nsybPhiC31_VT000355_VT037220_SPARC_D_CsChrimson** | 2024_07_08_experiment_01 | 8 | 2024_07_15_0022.lsm | 2024_07_15_0024.lsm | 2024_07_15_0023.lsm | 1 | 1 | 0 | 0 |  |
| **nsybPhiC31_VT000355_VT037220_SPARC_D_CsChrimson** | 2024_07_08_experiment_01 | 9 | 2024_07_15_0025.lsm | 2024_07_15_0026.lsm | 2024_07_15_0027.lsm | 1 | 0 | 0 | 0 |  |
| **nsybPhiC31_VT000355_VT037220_SPARC_D_CsChrimson** | 2024_07_08_experiment_01 | 10 | 2024_07_16_0001.lsm | 2024_07_16_0003.lsm | 2024_07_16_0002.lsm | 1 | 3 | 1 | 0 |  |
| **nsybPhiC31_VT000355_VT037220_SPARC_D_CsChrimson** | 2024_07_08_experiment_01 | 11 | 2024_07_16_0004.lsm | 2024_07_16_0006.lsm | 2024_07_16_0005.lsm | 1 | 2 | 0 | 0 |  |
| **nsybPhiC31_VT000355_VT037220_SPARC_D_CsChrimson** | 2024_07_08_experiment_01 | 12 | 2024_07_16_0007.lsm | 2024_07_16_0009.lsm | 2024_07_16_0008.lsm | 2 | 2 | 0 | 0 |  |
| **nsybPhiC31_VT000355_VT037220_SPARC_D_CsChrimson** | 2024_07_08_experiment_01 | 13 | 2024_07_16_0010.lsm | 2024_07_16_0012.lsm | 2024_07_16_0011.lsm | 0 | 1 | 0 | 0 |  |
| **nsybPhiC31_VT000355_VT037220_SPARC_D_CsChrimson** | 2024_07_08_experiment_01 | 14 | 2024_07_16_0013.lsm | 2024_07_16_0015.lsm | 2024_07_16_0014.lsm | 2 | 3 | 1 | 0 |  |
| **nsybPhiC31_27E08_VT037220_SPARC_D_CsChrimson** | 2024_07_22_experiment_01 | 15 | 2024_07_29_0006.lsm | 2024_07_29_0008.lsm | 2024_07_29_0007.lsm | 0 | 1 | 0 | 1 |  |
| **nsybPhiC31_27E08_VT037220_SPARC_D_CsChrimson** | 2024_07_22_experiment_01 | 16 | 2024_07_29_0009.lsm | 2024_07_29_0011.lsm | 2024_07_29_0010.lsm | 1 | 0 | 0 | 0 | This brain is mounted in the opposite orientation from the other brains (anterior side facing up). |
| **nsybPhiC31_27E08_VT037220_SPARC_D_CsChrimson** | 2024_07_22_experiment_01 | 17 | 2024_07_29_0012.lsm | 2024_07_29_0014.lsm | 2024_07_29_0013.lsm | 1 | 1 | 0 | 0 |  |
| **nsybPhiC31_27E08_VT037220_SPARC_D_CsChrimson** | 2024_07_22_experiment_01 | 18 | 2024_07_29_0015.lsm | 2024_07_29_0017.lsm | 2024_07_29_0016.lsm | 1 | 1 | 0 | 0 |  |
| **nsybPhiC31_27E08_VT037220_SPARC_D_CsChrimson** | 2024_07_22_experiment_01 | 19 | 2024_07_29_0018.lsm | 2024_07_29_0020.lsm | 2024_07_29_0019.lsm | 2 | 1 | 0 | 0 |  |
| **nsybPhiC31_27E08_VT037220_SPARC_D_CsChrimson** | 2024_07_22_experiment_01 | 20 | 2024_07_29_0021.lsm | 2024_07_29_0023.lsm | 2024_07_29_0022.lsm | 0 | 1 | 0 | 0 |  |
| **nsybPhiC31_27E08_VT037220_SPARC_D_CsChrimson** | 2024_07_22_experiment_01 | 21 | 2024_07_29_0024.lsm | 2024_07_29_0026.lsm | 2024_07_29_0025.lsm | 0 | 0 | 0 | 2 |  |
| **nsybPhiC31_27E08_VT037220_SPARC_D_CsChrimson** | 2024_07_22_experiment_01 | 22 | 2024_07_29_0027.lsm | 2024_07_29_0029.lsm | 2024_07_29_0028.lsm | 3 | 0 | 0 | 1 |  |
| **nsybPhiC31_27E08_VT037220_SPARC_D_CsChrimson** | 2024_07_22_experiment_01 | 23 | 2024_07_29_0030.lsm | 2024_07_29_0032.lsm | 2024_07_29_0031.lsm | 1 | 0 | 0 | 0 |  |
| **nsybPhiC31_27E08_VT037220_SPARC_D_CsChrimson** | 2024_07_22_experiment_01 | 24 | 2024_07_29_0033.lsm | NA | NA | 0 | 0 | 0 | 0 |  |

## References

1. Taube, J. S., Muller, R. U. & Ranck, J. B. Head-direction cells recorded from the postsubiculum in freely moving rats. I. Description and quantitative analysis. Journal of Neuroscience 10, 420–435 (1990).

2. Finkelstein, A. et al. Three-dimensional head-direction coding in the bat brain. Nature 517, 159–164 (2014).

3. Seelig, J. D. & Jayaraman, V. Neural dynamics for landmark orientation and angular path integration. Nature 521, 186–191 (2015).

4. Petrucco, L. et al. Neural dynamics and architecture of the heading direction circuit in zebrafish. Nat Neurosci 26, 765–773 (2023).

5. Moser, E. I., Moser, M.-B. & McNaughton, B. L. Spatial representation in the hippocampal formation: a history. Nat Neurosci 20, 1448–1464 (2017).

6. Jeffery, K. J., Jovalekic, A., Verriotis, M. & Hayman, R. Navigating in a three-dimensional world. Behav Brain Sci 36, 523–543 (2013).

7. LaChance, P. A., Dumont, J. R., Ozel, P., Marcroft, J. L. & Taube, J. S. Commutative Properties of Head Direction Cells during Locomotion in 3D: Are All Routes Equal? J. Neurosci. 40, 3035–3051 (2020).

8. Page, H. J. I., Wilson, J. J. & Jeffery, K. J. A dual-axis rotation rule for updating the head direction cell reference frame during movement in three dimensions. Journal of Neurophysiology 119, 192–208 (2018).

9. Angelaki, D. E. et al. A gravity-based three-dimensional compass in the mouse brain. Nat Commun 11, 1855 (2020).

10. Williams, M., Street, J. S., Burgess, N. & Jeffery, K. J. Head direction cells use a head-referenced dual-axis updating rule in 3D space. Commun Biol 9, (2026).

11. Shinder, M. E. & Taube, J. S. Three-dimensional tuning of head direction cells in rats. Journal of Neurophysiology 121, 4–37 (2019).

12. Maimon, G. & Abbott, L. F. Functional Logic of a Cognitive Brain System for Navigation. Annual Review of Neuroscience 49, 411–434 (2026).

13. Heinze, S. Variations on an ancient theme — the central complex across insects. Current Opinion in Behavioral Sciences 57, 101390 (2024).

14. Wilson, R. I. Neural Networks for Navigation: From Connections to Computations. Annu. Rev. Neurosci. 46, 403–423 (2023).

15. Green, J., Vijayan, V., Mussells Pires, P., Adachi, A. & Maimon, G. A neural heading estimate is compared with an internal goal to guide oriented navigation. Nat Neurosci 22, 1460–1468 (2019).

16. Lyu, C., Abbott, L. F. & Maimon, G. Building an allocentric travelling direction signal via vector computation. Nature 601, 92–97 (2022).

17. Lu, J. et al. Transforming representations of movement from body- to world-centric space. Nature 601, 98–104 (2022).

18. Kim, S. S., Hermundstad, A. M., Romani, S., Abbott, L. F. & Jayaraman, V. Generation of stable heading representations in diverse visual scenes. Nature 576, 126–131 (2019).

19. Basnak, M. A. et al. Multimodal cue integration and learning in a neural representation of head direction. Nat Neurosci 28, 1729–1740 (2025).

20. Fisher, Y. E., Lu, J., D’Alessandro, I. & Wilson, R. I. Sensorimotor experience remaps visual input to a heading-direction network. Nature 576, 121–125 (2019).

21. Okubo, T. S., Patella, P., D’Alessandro, I. & Wilson, R. I. A Neural Network for Wind-Guided Compass Navigation. Neuron 107, 924–940.e18 (2020).

22. Green, J. et al. A neural circuit architecture for angular integration in *Drosophila*. Nature 546, 101– 106 (2017).

23. Turner-Evans, D. et al. Angular velocity integration in a fly heading circuit. eLife 6, e23496 (2017).

24. Mussells Pires, P., Zhang, L., Parache, V., Abbott, L. F. & Maimon, G. Converting an allocentric goal into an egocentric steering signal. Nature 626, 808–818 (2024).

25. Westeinde, E. A. et al. Transforming a head direction signal into a goal-oriented steering command. Nature 626, 819–826 (2024).

26. Ishida, I. G. et al. Neuronal calcium spikes enable vector inversion in the *Drosophila* brain. Cell 189, 748–764.e25 (2026).

27. May, C. E. et al. Central complex representations of self-movement are sufficient to compute wind direction in flight. Science Advances 12, eaeh7220 (2026).

28. Laurens, J. & Angelaki, D. E. The Brain Compass: A Perspective on How Self-Motion Updates the Head Direction Cell Attractor. Neuron 97, 275–289 (2018).

29. Calton, J. L. & Taube, J. S. Degradation of Head Direction Cell Activity during Inverted Locomotion. J. Neurosci. 25, 2420–2428 (2005).

30. Liu, P., Sane, S. P., Mongeau, J.-M., Zhao, J. & Cheng, B. Flies land upside down on a ceiling using rapid visually mediated rotational maneuvers. Science Advances 5, eaax1877 (2019).

31. Dana, H. et al. High-performance calcium sensors for imaging activity in neuronal populations and microcompartments. Nature Methods 16, 649–657 (2019).

32. Wolff, T., Iyer, N. A. & Rubin, G. M. Neuroarchitecture and neuroanatomy of the *Drosophila* central complex: A GAL4-based dissection of protocerebral bridge neurons and circuits. J of Comparative Neurology 523, 997–1037 (2015).

33. Hulse, B. K. et al. A connectome of the *Drosophila* central complex reveals network motifs suitable for flexible navigation and context-dependent action selection. eLife 10, e66039 (2021).

34. Ache, J. M., Namiki, S., Lee, A., Branson, K. & Card, G. M. State-dependent decoupling of sensory and motor circuits underlies behavioral flexibility in *Drosophila*. Nat Neurosci 22, 1132–1139 (2019).

35. Klapoetke, N. C. et al. Independent optical excitation of distinct neural populations. Nature Methods 11, 338–346 (2014).

36. Isaacman-Beck, J. et al. SPARC enables genetic manipulation of precise proportions of cells. Nat Neurosci 23, 1168–1175 (2020).

37. Kamikouchi, A. et al. The neural basis of *Drosophila* gravity-sensing and hearing. Nature 458, 165– 171 (2009).

38. Kladt, N. & Reiser, M. B. Drosophila antennae are dispensable for gravity orientation. Preprint at 10.1101/2023.03.08.531317 (2023).

39. Turner-Evans, D. B. et al. The Neuroanatomical Ultrastructure and Function of a Biological Ring Attractor. Neuron 108, 145–163.e10 (2020).

40. Hulse, B. K., Stanoev, A., Turner-Evans, D. B., Seelig, J. & Jayaraman, V. A rotational velocity estimate constructed through visuomotor competition updates the fly’s neural compass. 2023.09.25.559373 Preprint at 10.1101/2023.09.25.559373 (2023).

41. McEwen, R. S. The reactions to light and to gravity in *Drosophila* and its mutants. Journal of Experimental Zoology Part A: Ecological Genetics and Physiology 25, 49–106 (1918).

42. Hadjitofi, A. & Webb, B. Dynamic antennal positioning allows honeybee followers to decode the dance. Current Biology 34, 1772–1779.e4 (2024).

43. Webb, B. The neurobiology of bee dance communication. Current Opinion in Neurobiology 97, 103176 (2026).

44. Frisch, K. V. The Dance Language and Orientation of Bees. (Harvard University Press, 1993). doi:10.4159/harvard.9780674418776.

45. Giraldo, Y. M. et al. Sun Navigation Requires Compass Neurons in *Drosophila*. Current Biology 28, 2845–2852.e4 (2018).

46. Seelig, J. D. & Jayaraman, V. Feature detection and orientation tuning in the *Drosophila* central complex. Nature 503, 262–266 (2013).

47. Green, J. & Maimon, G. Building a heading signal from anatomically defined neuron types in the *Drosophila* central complex. Current Opinion in Neurobiology 52, 156–164 (2018).

48. Fisher, Y. E., Marquis, M., D’Alessandro, I. & Wilson, R. I. Dopamine promotes head direction plasticity during orienting movements. Nature 1–7 (2022) doi:10.1038/s41586-022-05485-4.

49. Plitt, M. H. et al. Octopamine instructs head direction plasticity. Preprint at 10.64898/2025.12.11.693783 (2025).

50. Qi, K. K. & Yartsev, M. M. A Two-Dimensional Grid-Cell Code for Three-Dimensional Navigation in Freely Flying Bats. Preprint at 10.64898/2026.06.10.728358 (2026).

51. Buchanan, S. M., Kain, J. S. & de Bivort, B. L. Neuronal control of locomotor handedness in *Drosophila*. Proceedings of the National Academy of Sciences 112, 6700–6705 (2015).

52. Kabra, M., et al. APT: Animal Part Tracker v0.3.4. Zenodo 10.5281/ZENODO.6366082 (2022).

## References

1. Hulse, B. K. et al. A connectome of the *Drosophila* central complex reveals network motifs suitable for flexible navigation and context-dependent action selection. eLife 10, e66039 (2021).

2. Turner-Evans, D. B. et al. The Neuroanatomical Ultrastructure and Function of a Biological Ring Attractor. Neuron 108, 145–163.e10 (2020).

3. Eddy, J., Shenasa, A. H., Alfaro, P. M., Viveros, M. F. & Turner-Evans, D. B. Divergent excitatory and inhibitory signaling in a head direction circuit. Preprint at 10.64898/2026.01.18.700161 (2026).

4. Liu, W. W. & Wilson, R. I. Glutamate is an inhibitory neurotransmitter in the *Drosophila* olfactory system. Proc. Natl. Acad. Sci. U.S.A. 110, 10294–10299 (2013).

5. Jan, L. Y. & Jan, Y. N. L-glutamate as an excitatory transmitter at the Drosophila larval neuromuscular junction. The Journal of Physiology 262, 215–236 (1976).

6. Green, J. et al. A neural circuit architecture for angular integration in *Drosophila*. Nature 546, 101–106 (2017).

7. Lyu, C., Abbott, L. F. & Maimon, G. Building an allocentric travelling direction signal via vector computation. Nature 601, 92–97 (2022).

8. Eckstein, N. et al. Neurotransmitter classification from electron microscopy images at synaptic sites in Drosophila melanogaster. Cell 187, 2574–2594.e23 (2024).

9. Mussells Pires, P., Zhang, L., Parache, V., Abbott, L. F. & Maimon, G. Converting an allocentric goal into an egocentric steering signal. Nature 1–11 (2024) doi:10.1038/s41586-023-07006-3.

10. Westeinde, E. A. et al. Transforming a head direction signal into a goal-oriented steering command. Nature 1–8 (2024) doi:10.1038/s41586-024-07039-2.

